# Modelling cell growth under mechanical constraints

**DOI:** 10.64898/2026.12.10.773104

**Authors:** Gabriel David, Jagjot Arora, Thierry Bonnabaud La Bruyère, Cao Nguyen Duong, Shrikrishnan Sankaran, Rafael Libanori, Adélaïde Raguin

**Affiliations:** Cluster of Excellence on Plant Sciences (CEPLAS), Heinrich Heine University, Universitätsstraße 1, 40225, North Rhine Westphalia, Germany; Institute for Computational Cell Biology, Heinrich Heine University, Universitätsstraße 1, 40225, North Rhine Westphalia, Germany; INM-Leibniz Institute for New Materials, Saarland University, Campus D2 2, 66123 Saarbrücken, Germany; Complex Materials, Department of Materials, ETH Zürich, Zürich 8093, Switzerland; Laboratoire Bordelais de Recherche en Informatique (LaBRI - UMR 5800), CNRS, Univ. Bordeaux, Bordeaux INP, Talence, 33405, France

**Keywords:** ELM, *E. coli*, hydrogels, microscopy, rheology, Cellular Potts Model, CompuCell3D, stochastic simulations, biophysical modelling, statistical physics

## Abstract

Engineered living materials (ELMs), in which genetically modified bacteria are encapsulated within hydrogels, intrinsically rely on confined growth dynamics. Despite their role in applications, the impact of the encapsulating matrix on the cell proliferation and migration properties has remained elusively characterised, making a major bottleneck for ELM design. To alleviate this hurdle, we developed an advanced multidisciplinary approach. We characterised a bacteria-hydrogel system composed of *E. coli* colonies growing in LB medium-agarose-dextran gels, combining 3D confocal microscopy with rheological measurements of the encapsulating matrix. Image analysis reveals a morphological transition from compact to sparse bacteria colonies with changing mechanical properties of the gel, that we identified as a Zener material. To specifically capture single-cell morphology, matrix viscoelasticity, and the resulting constrained growth of bacteria, we developed and applied a data-driven numerical twin based on a Cellular Potts Model. Our model quantitatively reproduces the observed morphological transition of bacteria colonies and demonstrates that the mechanical constraints exerted by the matrix do not only act as a passive barrier but strongly affect *E. coli* cells, first, their motility regime (reorientation *versus* linear motion), second, their elongation. Overall, this study provides a calibrated mechanistic framework linking the viscoelastic properties of the gel to colony organisation, a first step towards the rational design of ELMs.

## 1 Introduction

Cell growth under mechanical constraints is constitutive in a variety of biological systems, ranging from morphogenesis, to tumour development, and biofilms formation. Genetically modified bacteria embedded within hydrogel matrices are a prominent class of engineered living materials (ELMs) [1], which also intrinsically rely on confined growth dynamics. Such bacterial biosensors are primarily developed for environmental, food, and health monitoring applications [2]. Beyond sensing, encapsulating algae and bacteria in hydrogels or silica-based matrices has also proven effective for more advanced functions, like bioremediation and bioprocessing, *e.g.* actively removing waterborne contaminants [3] or fixing carbon dioxide [4], as well as for chemical delivery, *e.g.* producing hydrogen under light-driven conditions [5]. Furthermore, the integration of bacteria into hydrogels has, for instance, enabled the fabrication of 3D-printed architectures tailored for pollutant degradation and cellulose production [6, 7].

As compared to unconstrained cultures, bacteria encapsulation in ELMs offers key advantages. In addition to preventing bacteria leakage in the surrounding environment, their embedding also protects bacteria against shear stress and contamination, permits denser biomass packing, and simplifies biomass separation from bioproducts [8, 9]. Ultimately, this allows for low cost real-time tracking of analytes in complex environments [2, 10, 11].

Despite these assets, bacteria encapsulation within a matrix also involves an intricate coupling between bacterial growth dynamics and the mechanical constraints of the embedding material [12]. Precisely, the interactions between the cells and the hydrogel matrix are highly nonlinear and sensitive to both the physiological state of the embedded microorganisms and the mechanical properties of the encapsulating material [8, 13]. As a result, the development cycle of ELMs is often hindered by long and costly experimental campaigns, and optimising ELMs remains a significant challenge.

To support experimental efforts, the development of numerical twins directly parametrised using experimental data largely remains an open task. Yet, such numerical approaches hold the potential to shorten trial-and-error development cycles, provide predictive insights for the rational design of ELMs, and build a framework accounting for the multiple mechanical and biochemical parameters of the system, which are often case-specific and difficult to generalise.

While numerical frameworks for simulating multicellular systems exist, most of them are ill-suited for the specific architecture and mechanics of ELMs. Vertex models are primarily designed for confluent tissues, where cells form cohesive sheets rather than discrete bacterial colonies within a bulk matrix [14]. Diffusion-based models developed for ELMs may capture chemical transport in hydrogels but typically treat the matrix as static and ignore its mechanical properties [15, 16]. Conversely, mechanical models of ELMs have been developed to assess the bulk stiffness of cell-laden gels, but only representing bacteria as passive inclusions while not accounting for their constrained growth resulting from both the material properties and the collective bacteria competition [17, 18]. Additional numerical models have recently been proposed, yet they focus either on modelling the production and distribution of chemicals onto static geometries [19] or on investigating bacteria spread within pre-existing structures [20]. Finally, some agent-based models of bacteria embedded in soft materials have also been built by accounting for individual cell shapes and interactions, but representing the matrix as a uniform stiffness [21] or an osmotic environment [22], and not capturing the coupled cell-material features of ELMs. As a result, to our knowledge, no existing framework simultaneously considers single cell behaviour, matrix mechanics, and growth induced constraints within a unified model.

To bridge this gap, we construct the first bacteria-hydrogel numerical twin composed of cells embedded in mechanically defined gels. We ground our approach on the lattice-based Cellular Potts Model (CPM) framework, allowing us to model system dynamics *via* energy minimisation rather than force equilibrium. Although the CPM has been extensively used to study cell-cell interactions in tissues [23, 24, 25], its application to the mechanics of bacteria-hydrogel ELMs is novel. We extended the CompuCell3D (CC3D) software, a flexible, plugin-based implementation of the CPM, ideal for coupling cell-scale morphology with bulk material mechanics. Precisely, we developed two custom CC3D plugins to: i) enforce the specific rod-shaped bacteria morphology and ii) model the embedding matrix as a viscoelastic medium with defined elastic moduli and tunable relaxation time. This framework was then used to model *E. coli* bacteria colonies growing in a matrix composed of LB medium-agarose-dextran gels, for which 3D time-lapse microscopy was acquired and rheological characterisation performed. We developed custom image analysis pipelines to extract key colony observables, which, complemented by biophysical parameters from the literature [13, 26, 27], served to calibrate the model. Notably, we show that, once calibrated, the model reproduces the experimental colony morphologies across the three gel formulations, thereby capturing the main features of the mechano-biological coupling. This work does not only present an advanced data-driven framework for building numerical twins of bacteria-hydrogel ELMs, but it also illustrates its explanatory power for *E. coli* colonies grown in LB medium-agarose-dextran gels, serving as a proof of concept and grounding a first step towards broader applications.

## 2 Methods

### 2.1 Experimental methods

#### 2.1.1 Choice of the system

We focus on *E. coli* colonies encapsulated in hydrogels made of agarose mixed with Luria Broth (LB) medium (15.5 g/L) and an increasing dextran concentration (*i.e.* 0, 1, and 2 wt% with Mw = 500,000 g/mol). These gel formulations were chosen to vary the mechanical properties of the material through the dextran concentration, as inspired by the gel compositions tested, without LB medium, in Cacopardo et al.’s study [28]. In our gels, dextran affects both elasticity and viscosity (Section 3.1), so their effects on growth and morphology are not decoupled. Besides, we chose *E. coli* for being one of the best-studied prokaryotic model organisms. Its extensively studied rod-shaped morphology, physiology [29, 30], cell envelope properties [26], and division dynamics under mechanical constraints [13, 17, 27, 31] provide a robust foundation for the physical calibration of our numerical twin.

#### 2.1.2 Rheological data acquisition

### Gel preparation

A stock solution containing 2 wt% of agarose low melting (Apollo Scientific Limited) in deionised water containing LB at a concentration of 15.5 g/L (LB medium, Miller’s modification, Sigma-Aldrich) was prepared. The agarose was dissolved by heating the mixture in a 700 W domestic microwave (Weber Home) at maximum power, with 15-second pauses to manually stir the mixture and prevent boiling. While the solution remained hot and liquid, the stock agarose solution was divided into three separate flasks, and dextran (Mw = 500,000 g/mol, abcr GmbH) was added to achieve final concentrations of 0, 1, and 2 wt%. These LB medium-agarose-dextran mixtures were heated again in the microwave until complete dissolution of dextran was achieved. The resulting LB medium-agarose-dextran gels were stored at 4 *^◦^*C until rheological characterisation to prevent microbial growth and contamination.

### Rheological characterisation

Solidified hydrogel stock solutions stored at 4 *^◦^*C were heated in a microwave until melted, and 0.5 mL was pipetted onto the sand-blasted bottom plate of a rheometer preheated to 37 *^◦^*C, equipped with a 25 mm sand-blasted parallel-plate geometry. The top plate was lowered to spread the liquid sample and create a 1 mm gap. Excess material was carefully removed with cotton swabs. The temperature was then lowered from 37 *^◦^*C to 20 *^◦^*C at a constant cooling rate of 1 *^◦^*C/min to obtain controlled, reproducible solidification of the samples, after which they were increased to 37 *^◦^*C at a heating rate of 1 *^◦^*C/min before starting the measurement. Creep and amplitude sweep measurements were conducted on three samples per formulation, and stress-strain curves on three to five, all at 37 *^◦^*C. Stress-strain curves in shear mode were obtained under strain control at a constant shear rate of 0.01 s*^−^*^1^. Amplitude sweeps were performed at 1 Hz, varying the shear strain logarithmically from 0.01% to 100% over 25 data points. The limit of the linear viscoelastic region (LVR) was defined as the strain at which *G^′^* falls 5% below its plateau value, taken as the mean of the first five points; the values of *G^′^* and *G^′′^* reported here are those at this limit. Creep tests consisted of a constant shear stress of 50 Pa for 300 s, followed by recovery at zero stress until about 900 s. This stress, near the upper end of the elastic deformation regime in the quasi-static stress-strain curves, induces strains (0.4–0.9%) slightly above the LVR limit, in a weakly non-linear regime comparable to the strains generated by growing colonies [32]. The applied stress (50 Pa) and strain (1%) were therefore chosen to probe the hydrogel’s time-dependent mechanical response near this physiologically relevant deformation regime.

#### 2.1.3 Microscopy image acquisition

*E. coli* cultures were grown in hydrogels composed of LB medium, 2 wt% agarose, and varying concentrations of dextran (*i.e.* 0, 1, or 2 wt%). The spatio-temporal growth of bacteria colonies was monitored by 3D time-lapse microscopy. 3D image stacks of bacteria growth were monitored for approximately 360 minutes under standard incubation conditions at 37 *^◦^*C, with images acquired every 30 minutes using a pre-warmed Zeiss Cell Discoverer 7 microscope equipped with a Zeiss LSM 900 (Zeiss, Oberkochen, Germany). Imaging was performed with a Zeiss Plan-Apochromat 50x/1.2 objective and a 1x tube lens (Optovar). Excitation and emission were set to 561 nm and 565–700 nm, respectively, to visualise mCherry-expressing bacteria. Images of 703 × 703 pixels (pixel size: 0.11 *µ*m; pixel dwell time: 0.75 *µ*s) with 10.56 *µ*m Z-stacks (0.33 *µ*m steps) were acquired using ZEN 3.8 Blue software (Zeiss). The resulting physical volume of one voxel in the 3D microscopy images is *V*_voxel_ ≈ 4 × 10*^−^*^3^ *µ*m^3^. Confocal image stacks were subsequently deconvolved using the LSM Plus processing function in ZEN 3.8 Blue. Each time-lapse series corresponds to one field of view acquired in one well. We analysed 2, 4, and 2 series for gel formulations with 0, 1, and 2 wt% dextran concentration, respectively, corresponding to 20, 25, and 19 segmented colonies at *t* = 360 min.

### 2.2 Modelling methods

#### 2.2.1 Viscoelastic modelling of the gel

Creep and recovery phases were fitted jointly, excluding transient inertia artifacts at stress onset and release to improve the fit accuracy and using the curve_fit function from the SciPy library with the Trust Region algorithm. The four models were the Maxwell, Kelvin-Voigt, Burgers, and Zener models [33] (see Supplementary Information Section 11.3).

#### 2.2.2 Cellular Potts Model and CC3D software

To build our bacteria-hydrogel numerical twin, we used CC3D, an implementation of the Cellular Potts Model (CPM) also known as the Glazier-Graner-Hogeweg model [34, 35]. The CPM model is a lattice approach that maps a multicellular system onto a cubic grid of voxel sites, where each site is assigned an integer value, thereby defining labelled areas that represent either cells or their embedding matrix. By convention, the value 0 is given to the lattice sites corresponding to the medium, also called background, while non-zero integers allow distinguishing the cells. The configuration of the lattice is linked to an energy function called Hamiltonian. In CC3D, such a Hamiltonian, H_CC3D_, is written as a sum of various terms:

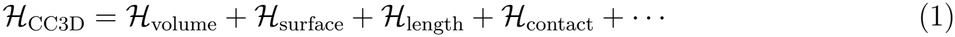

where H_volume_, H_surface_, and H_length_ allow controlling cell volume, surface, and length, respectively, while H_contact_ governs the contact affinities between cells and with the medium. Additional energy terms can be taken into account by selecting the corresponding CC3D plugins. In CC3D, energy terms are defined as harmonic potentials, making them intrinsically simple. For instance, the energy term relating to the surface of a cell is: H_surface_ = *λ*_surface_ (*S* − *S*_target_)^2^, such that it is minimal when the surface of the simulated cell, *S*, reaches the surface target value, *S*_target_, modulated by the phenomenological intensity *λ*_surface_.

The CC3D dynamics is based on a Metropolis-Hastings algorithm which tends to globally minimise the CC3D Hamiltonian, H_CC3D_, through a Monte Carlo method. At each Monte Carlo step, both a lattice site *i* and one of its neighbouring sites *j* are selected at random. A change is attempted where the identity (cellular or medium) of the site *i* is copied to the site *j*, a process called pixel in 2D, or voxel in 3D, copy. The variation of the system energy, ΔH, between the initial configuration, H_initial_, and that of the final one, H_final_, is computed. If it is negative, the attempted change is always accepted, while if it is positive, it is only accepted with a probability of exp(−ΔH*/T*_CC3D_), where *T*_CC3D_ represents the Potts temperature that accounts for the system fluctuations. This process is repeated iteratively to simulate the stochastic dynamics of the system through time.

The CC3D framework offers significant advantages over force-based solvers. First, expressing shape, growth, and interaction constraints as Hamiltonian terms simplifies parametrisation by avoiding the definition of explicit force laws. Second, mapping cells onto a coarse-grained lattice bypasses spatial resolution issues, thereby eliminating the need for continuous boundary tracking. Finally, because the system dynamics relies on a global Monte Carlo minimisation that resolves competing effects amongst all the cell-level terms, CC3D reduces computational needs compared to solving coupled differential equations.

Technically, CC3D is organised as a C++ core, that computes all energy terms and evaluates the probability for a change to be accepted. This core communicates with XML and Python layers that together allow defining, tuning, and tracking the simulation parameters and variables. The core code of CC3D is organised such that each energy term of H_CC3D_ corresponds to a plugin. A key feature of CC3D is the possibility to add in house-designed plugins, thereby allowing to define custom energy terms. In this study, we exploit this modularity in order to define viscoelastic properties for the medium and make cells adopt rod-like shapes.

## 3 Results

### 3.1 Rheological data analysis

#### 3.1.1 Analysis of the creep recovery data

The shear strain, *γ*(*t*), recorded during the creep recovery experiments is analysed to estimate the values of the elastic, viscoelastic, and plastic deformation terms. For each gel formulation (*i.e.* 0, 1, and 2 wt% dextran concentration), we extracted three characteristic strain fractions based on the response at the stress release time, *t*_release_, and the end of the recovery phase, *t*_end_, under a constant applied stress of 50 Pa. The instantaneous elastic recovery is defined by the immediate strain drop upon stress removal and reflects the reversible energy storage. The viscoelastic recovery is defined by the time-dependent return of strain following stress release and characterises the delayed molecular reorganisation of the gel network. Finally, the plastic deformation corresponds to the residual strain remaining at *t*_end_. They are quantified by their respective fractions, *ϕ*_el_, *ϕ*_ve_, and *ϕ*_pl_, that together sum up to 100% (see details in the Supplementary Information Section 11.4 and Fig. 9).

Fig. 1A shows that while the different gel formulations behave predominantly as elastic materials, the addition of dextran induces a discernible shift in the recovery modes. The fraction of instantaneous elastic recovery, *ϕ*_el_, decreases while the dextran concentration increases, dropping from 66.2±8.0% to 60.1±0.7%, and 54.5±3.5%, at 0, 1, and 2 wt% dextran concentration, respectively. Concurrently, the fraction of plastic deformation, *ϕ*_pl_, increases, doubling from 10.3 ± 6.5% at 0 wt% dextran concentration to 21.7±2.1% at 2 wt% dextran concentration. Instead, the fraction of viscoelastic recovery, *ϕ*_ve_, remains relatively stable around 23 − 25% across all gel formulations. In Fig. 1B, the amplitude sweep experiments reveal that increasing the dextran concentration from 0 to 2 wt% increases the storage modulus, *G^′^*, by about 19%, from 12.6 to 15.0 kPa, whereas the loss modulus, *G^′′^*, shows a much larger relative increase of about 54%, from 0.73 to 1.12 kPa. These observations highlight the complex, hybrid mechanical features of the LB medium-agarose-dextran gel, combining elasticity with dissipation and permanent deformation capabilities.

**Figure 1:**
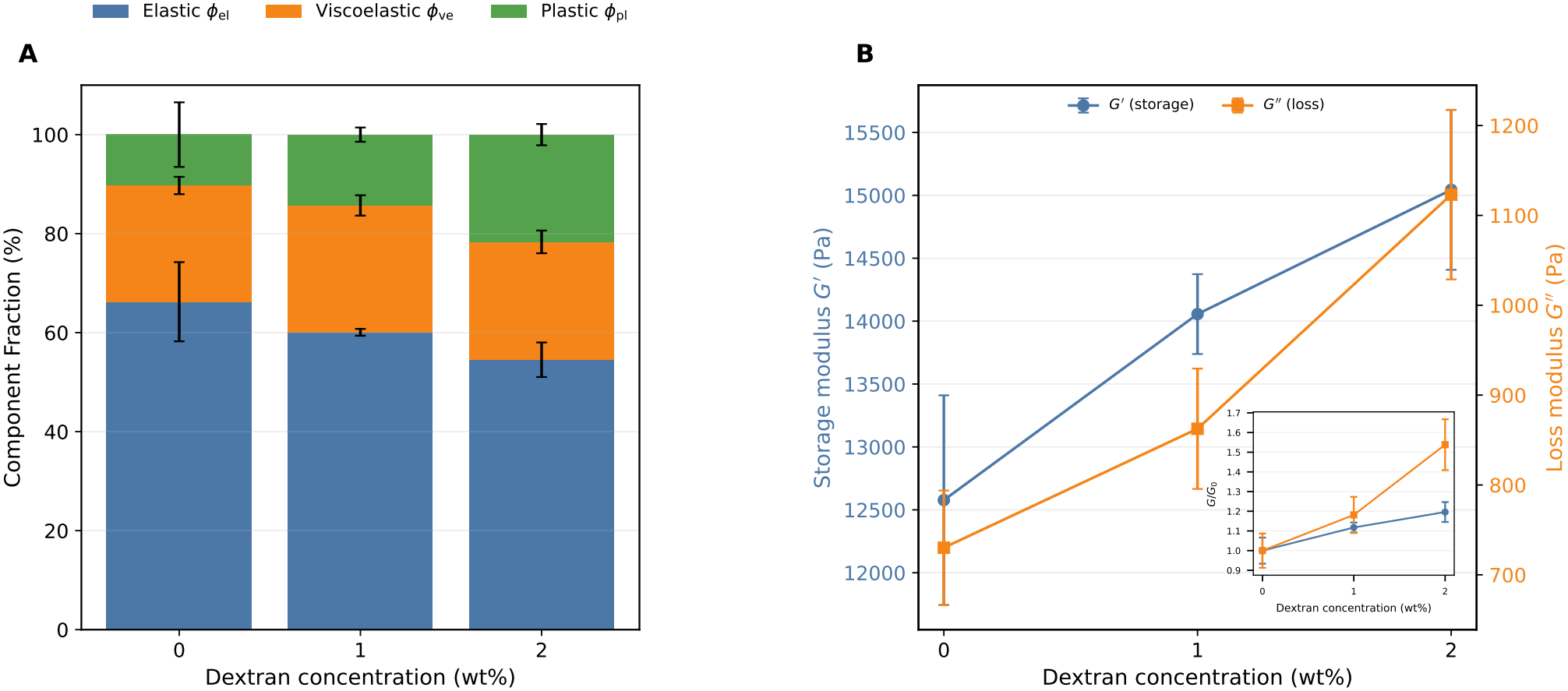
Rheological characterisation of LB medium-agarose-dextran gel formulations. (**A**) Stacked bar plot of the components extracted from the creep recovery experiments, for the three gel formulations (0, 1, and 2 wt% dextran concentrations). The y-axis shows the component fraction (%). Blue, orange, and green bars indicate the fractions of the instantaneous elastic recovery, *ϕ*_el_, viscoelastic recovery, *ϕ*_ve_, and plastic deformation, *ϕ*_pl_, components, respectively. Error bars show the standard deviation across replicate measurements. (**B**) Linear viscoelastic moduli measured by amplitude sweep experiments as a function of the dextran concentration. The left y-axis (blue circles and line) shows the storage modulus *G^′^* (in Pa). The right y-axis (orange squares and line) shows the loss modulus *G^′′^* (in Pa). Error bars show the standard deviation across replicate measurements. The inset shows the same moduli, but normalised by their respective values at 0 wt% dextran.

#### 3.1.2 Selection of the rheological model of the gel

Creep recovery curves were fitted using the theoretical predictions of the Kelvin-Voigt, Maxwell, Burgers, and Zener rheological models. The Kelvin-Voigt model systematically returned very poor fitting with the experimental curves (data not shown), owing to the fact it does not include instantaneous elasticity, *ϕ*_el_, which is prominent in all the collected data, as illustrated by Fig. 1A. Fig. 2A highlights that the Maxwell model does not only perform significantly worse than the Burgers and Zener ones, but it also displays a much higher variability, with a larger error bar. Statistically, both the Burgers and Zener models provide excellent fits across the distinct gel formulations. While the Burgers model yields *R*^2^ *>* 0.99 for most samples, its performance significantly drops for specific cases (*e.g. R*^2^ ≈ 0.95 for 0 wt% dextran concentration). In contrast, the Zener model demonstrates superior robustness, maintaining *R*^2^ *>* 0.99 for all samples, including those where the Burgers model fails to capture the whole trend. Additional observations motivate the choice of the Zener over the Burgers model to describe our LB medium-agarose-dextran gels. First, the shear viscosity of the Maxwell element in the Burgers model, *η*_1_, is very high (ca. 10^7^ Pa·s) as compared to its Zener counterpart. Over the 300 s of the creep phase, the corresponding flow, *σ*_0_*t/η*_1_, amounts to only 5–10% of the peak strain, whereas the plastic fraction measured at the end of the recovery, *ϕ*_pl_, reaches 10–22%. Consequently, the residual strain is more likely driven by permanent structural deformation of the gel network than by viscous flow. Second, such agarose-dextran gels have also been previously depicted using a Zener model [28, 36, 37].

**Figure 2:**
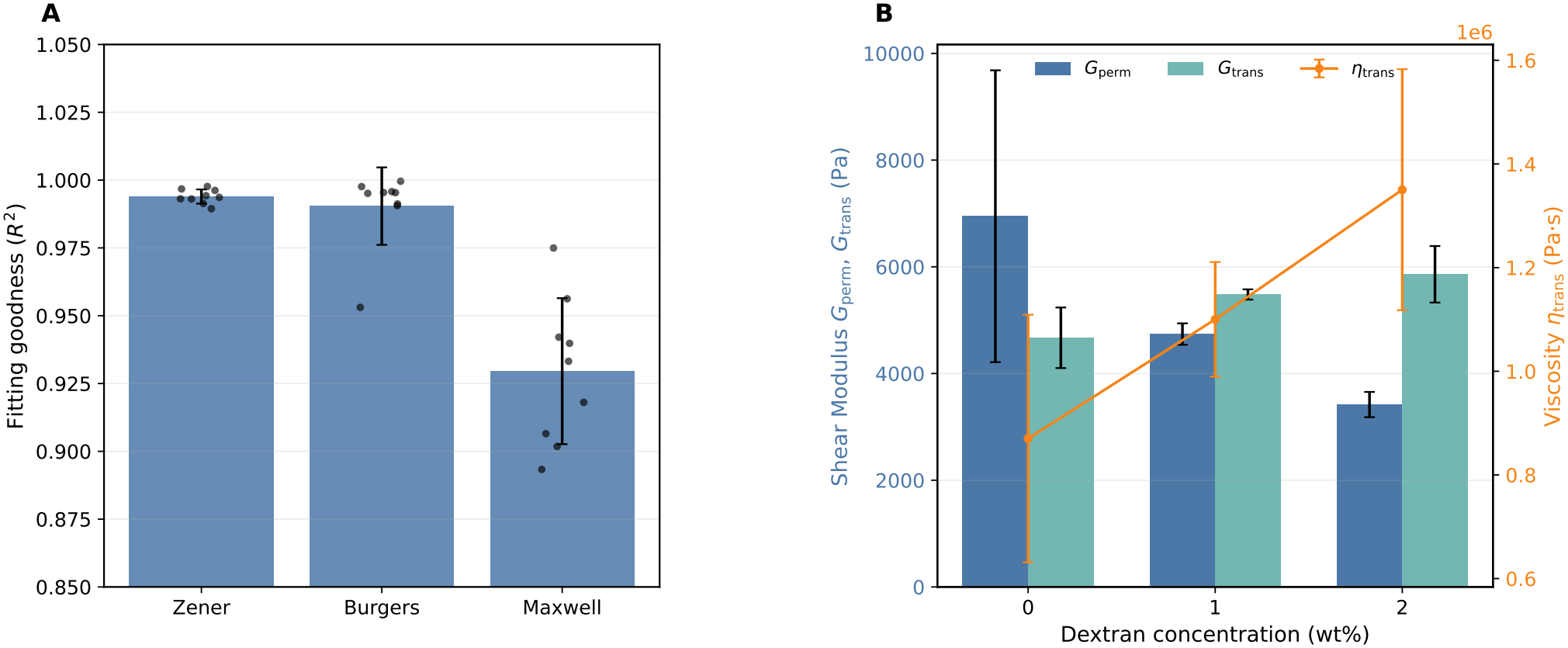
Fitting goodness (*R*^2^) and fitted Zener parameters from the creep recovery experimental curves. (**A**) Goodness (*R*^2^) of the fits performed on the experimental creep recovery curves, using the Zener, Burgers, and Maxwell rheological models. Blue bars show the mean *R*^2^ value across all fitted creep recovery curves, error bars the standard deviation across replicate measurements, and black points the individual samples. (**B**) Fitted parameter values obtained for the Zener model, for the three gel formulations. The left y-axis shows the shear moduli (in Pa): the permanent shear elastic modulus, *G*_perm_, is shown in blue and the transient shear elastic modulus, *G*_trans_, in teal. The right y-axis shows the viscosity, *η*_trans_, (in Pa·s), in orange. Error bars show the standard deviation across replicate measurements.

In Fig. 2B, the permanent shear elastic modulus, *G*_perm_, decreases with the dextran concentration, from 6.9 ± 2.7 kPa to 4.7 ± 0.2 kPa and 3.4 ± 0.2 kPa at 0, 1, and 2 wt%, consistently with the decrease of *ϕ*_el_, whereas the transient modulus, *G*_trans_, increases, from 4.7±0.6 kPa to 5.5±0.1 kPa and 5.9 ±0.5 kPa. Their sum, *G*_perm_ +*G*_trans_, varies moderately (11.6 ±2.2, 10.2 ±0.2, and 9.3 ±0.3 kPa, at 0, 1, and 2 wt%) and lies below *G^′^* at the LVR limit. This is because the creep strains (0.4– 0.9%) exceed the LVR limit (0.13–0.21%), where the gel softens: *G^′^* measured at these strains is comparable to *G*_perm_+*G*_trans_. The Zener parameters thus describe the gel at the strains measured in the weakly nonlinear regime (see Section 2.1.2). Besides, the Maxwell time of the transient branch,

*τ*_M_ = *η*_trans_*/G*_trans_, calculated from the mean parameters, is 187, 201, and 230 s at 0, 1, and 2 wt% dextran concentration, respectively, while the creep retardation time, *τ*_ret_ = *τ*_M_(1 + *G*_trans_*/G*_perm_), which governs the strain curves, is 312, 433, and 625 s, for the same gel formulations.

### 3.2 Microscopy data analysis

#### 3.2.1 Brightness analysis

The initial analysis focussed on image brightness to guide their subsequent processing. For each time point and condition, the images were manually thresholded to generate a binary mask, allowing to distinguish the foreground (bright voxels corresponding to bacterial cells) from the background (pure gel). As the signal brightness decreased over time, the threshold was lowered accordingly, so as to retain a visually comparable amount of bacterial material from one time point to the next. The mean brightnesses, *µ*_signal_ and *µ*_noise_, of foreground and background regions, respectively, along with the standard deviation of the noise region, *σ*_noise_, were calculated. A constant decrease in the signal quality through time was quantified using the contrast-to-noise metric (*µ*_signal_ − *µ*_noise_)*/σ*_noise_ (Fig. 3A). For the gel formulation with 0 wt% dextran concentration, the metric dropped from 59.0 ± 1.9 at the initial time point to 28.5 ± 1.4 after 360 minutes. A similar trend was observed for all gel formulations, with the 2 wt% dextran starting at a lower value (*i.e.* 49.4 ± 9.1) and dropping down to 21.6 ± 0.5 at the end of the experiment. This degradation in signal quality, particularly the loss of sharp contours in regions with densely connected cells, prevents reliable instance segmentation of individual cells within dense colonies, thus requiring the integration of manual interventions in the image analysis pipeline, to ensure data accuracy and relevance.

#### 3.2.2 Cell-level segmentation and estimation of the number of cells per colony

Given the limitations in image quality, estimating the cell volume required a fully manual approach, which was performed on 180 carefully selected cells, with 5 cells per time point and per gel formulation, from one image series per formulation. Those were either well-contourable cells at the periphery of dense colonies for gel formulations with 0 wt% and 1 wt% dextran concentrations, or isolated cells within sparsely distributed colonies for the gel formulation with 2 wt% dextran concentration. Bacteria cells were segmented by manually drawing polygons around their contours directly on the raw images across multiple Z-slices [38]. These polygons were then converted into instance segmentation masks by rasterisation. Analysing the mean cell volume in Fig. 4A revealed an apparent decrease in cell size over time, concomitant with the reduction in signal brightness. As the cell contours were drawn on the images, the apparent volume depends on the signal level, and we interpret the observed cell shrinkage as, at least partly, an artifact rather than a genuine drop of the cell volume. From 150 min onward, the apparent cell volume is almost the same across gel formulations, ca. 1.4–1.7 *µ*m^3^, suggesting that in fact the cell volume is not strongly affected by the mechanical properties of the gel. Yet, to account for the impact of the brightness on the measurement of the cell volume, we defined the reference bright volume of each gel, noted *V ^∗^*. That is the effective volume of a reference *E. coli* cell (*v_E.coli_* ≈ 1 *µ*m^3^) convoluted by the microscope Point Spread Function (PSF) which depends on the gel formulation and related opacity. We measured the reference bright volume, *V ^∗^*, by averaging the volume of the segmented cells in each gel formulation throughout the time-course, such that it is equal to 2.62 ± 2.15 *µ*m^3^, 2.24 ± 1.03 *µ*m^3^, and 1.93 ± 0.67 *µ*m^3^, for 0 wt%, 1 wt%, and 2 wt%, respectively. Considering the relationship *V ^∗^* = *k*_PSF_ · *v_E.coli_*, the PSF-induced distortion factor *k*_PSF_ ranges from 1.93 to 2.62. Using this normalisation factor, we were able to estimate the average number of cells per colony at time *t*, ⟨*N* (*t*)⟩, as:

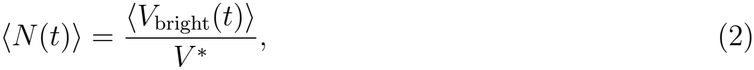

where ⟨*V*_bright_(*t*)⟩ is the average bright volume of the colony (see the Section 3.2.3). Here, we use a time-independent *V ^∗^* as a simplification, and since the apparent cell volume decreases with the signal brightness, ⟨*N* (*t*)⟩ is probably underestimated at late time points. This does not affect the qualitative conclusion that proliferation is reduced at 0 wt% dextran, which is already apparent in the bright volume of the colonies, independent of *V ^∗^*. At the end of the experiment (*t* = 360 min), the estimated number of cells per colony reached ⟨*N* (360)⟩ ≈ 11.4 ± 2.6 cells per colony, for the gel formulation with 0 wt% dextran concentration, while it increased to 28.6 ± 3.7 and 31.9 ± 4.9 for the gel formulations with 1 wt% and 2 wt% dextran concentrations, respectively (Fig. 4B), showing that cell proliferation is affected by the mechanical properties of the gel. Quoted uncertainties on ⟨*N* (360)⟩ are standard errors of the mean. Finally, as shown in Fig. 4C, we also estimated the aspect ratio of the same cells. A direct 3D estimate is biased by the anisotropy of our acquisitions. The axial voxel size (0.33 *µ*m) is three times larger than the lateral one (0.11 *µ*m), and the PSF elongates each cell along the optical axis. To limit this artefact, each 3D cell mask was projected onto the XY plane according to maximum intensity along the Z-axis, and the aspect ratio was computed as the ratio of the major to the minor axis of the projected mask. This 2D estimate underestimates the aspect ratio of cells tilted out of the imaging plane, and the measurement remains difficult owing to the opacity of the gel, as reflected by the large spread of the data. Yet, the birth aspect ratios inferred from our simulations (see Section 3.3.5) lie within one standard deviation of these measurements.

#### 3.2.3 Colony-level morphometric analysis

Microscopy acquisition allowed for the observation of distinct growth patterns (Figs. 3B-D) depending on the dextran concentration in the gel formulation, justifying the morphology analysis of the bacteria colonies. We defined as a colony either a compact group of cells, for gel formulations with 0 wt% and 1 wt% dextran concentrations, or a sparse cluster, for the formulation with 2 wt% dextran concentration, with the additional criterion that a colony originates from the same mother cell at the initial acquisition time. We performed the instance segmentation of such colonies in our 3D time-lapse series data, using a watershed algorithm on a flat map [39]. Manually placed seeds served as starting points for the segmentation, which was constrained to operate only within the binary mask of a colony as defined in the Section 3.2.1 [40]. No automated tracking was performed. Colony-level statistics are computed across the colonies segmented at each time point. For each segmented colony, various morphometric parameters were calculated at each time point. First, the bright volume of a segmented colony, *V*_bright_, was defined as the total number of foreground voxels of a colony multiplied by the physical volume of one voxel in the 3D microscopy images, *V*_voxel_ (in *µ*m^3^), which serves as a proxy for the volume of the colony. Second, the convex hull volume of a segmented colony, *V*_CH_, is the volume of the 3D convex hull enclosing the colony, calculated using the Qhull algorithm of the Python library SciPy (*i.e.* scipy.spatial.ConvexHull) [41]. Third, the solidity of a segmented colony, *S*, was defined as the ratio of the bright volume, *V*_bright_, to the convex hull volume, *V*_CH_, of a segmented colony, in order to measure the occupancy of the colony in the hull volume. Thus, the solidity, *S*, ranges from 0 to 1, for infinitely sparse *versus* perfectly dense colonies, respectively. Finally, the voxel-voxel distance distribution within a colony was calculated to characterise the internal spatial arrangement of bright regions, such that the distribution spread provides a signature of the colony average morphology. Precisely, the set of Euclidean distances between all foreground voxels was computed using the pdist algorithm of the Python library SciPy (*i.e.* scipy.spatial.distance).

**Figure 3:**
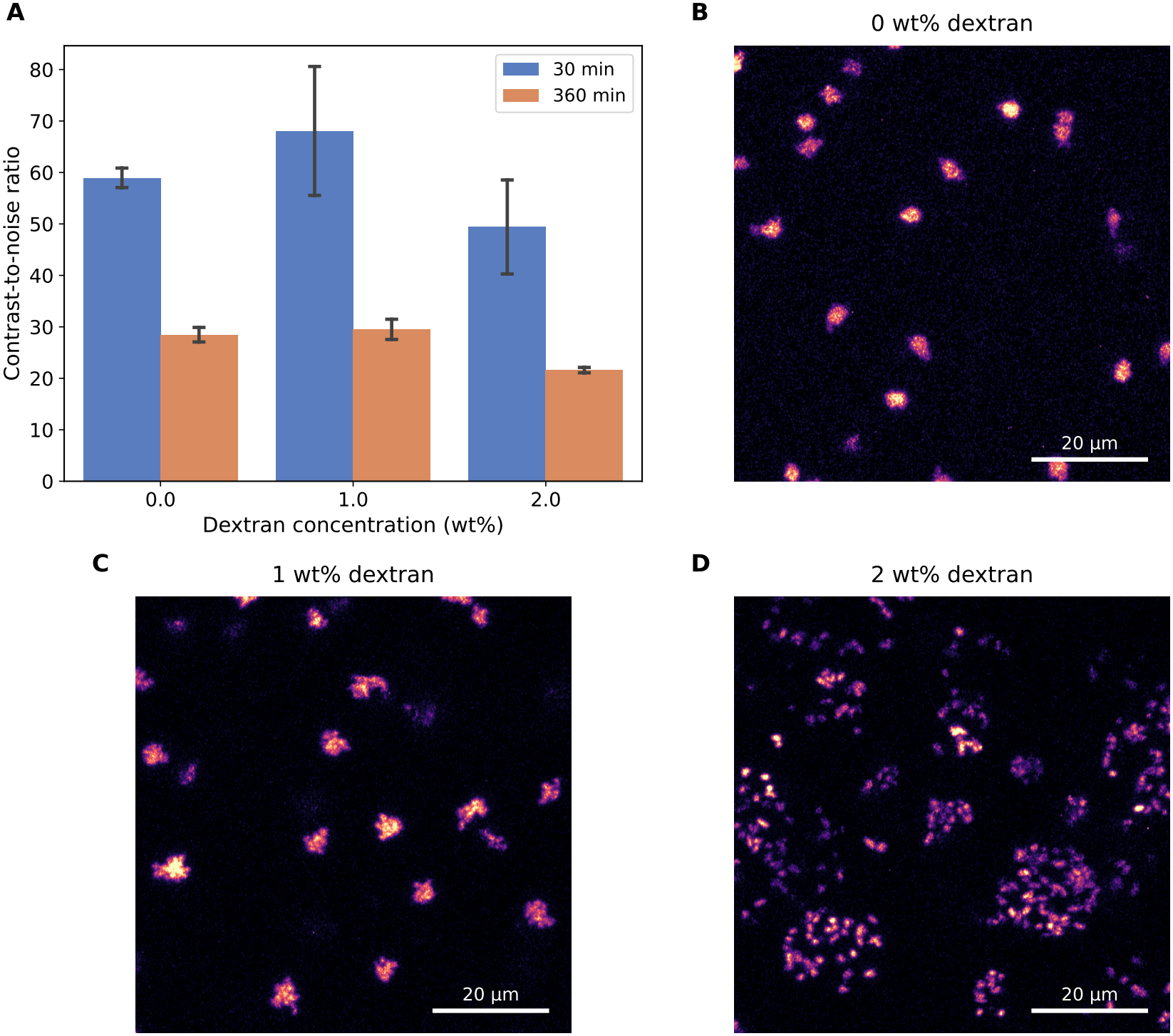
Image contrast and representative confocal microscopy images. (**A**) Contrast-to-noise ratio measured for gel formulations with 0, 1, and 2 wt% dextran concentrations, at 30 min (blue bars) and 360 min (orange bars). Error bars show the standard deviation across replicate measurements. (**B-D**) Representative confocal microscopy images of mCherry-expressing *E. coli* colonies at 360 min in gel formulations containing 0 wt% dextran (**B**), 1 wt% dextran (**C**), and 2 wt% dextran (**D**). Images are projections along the z-axis, displayed with a magma colour map, with brighter colours corresponding to higher fluorescence intensity.

**Figure 4:**
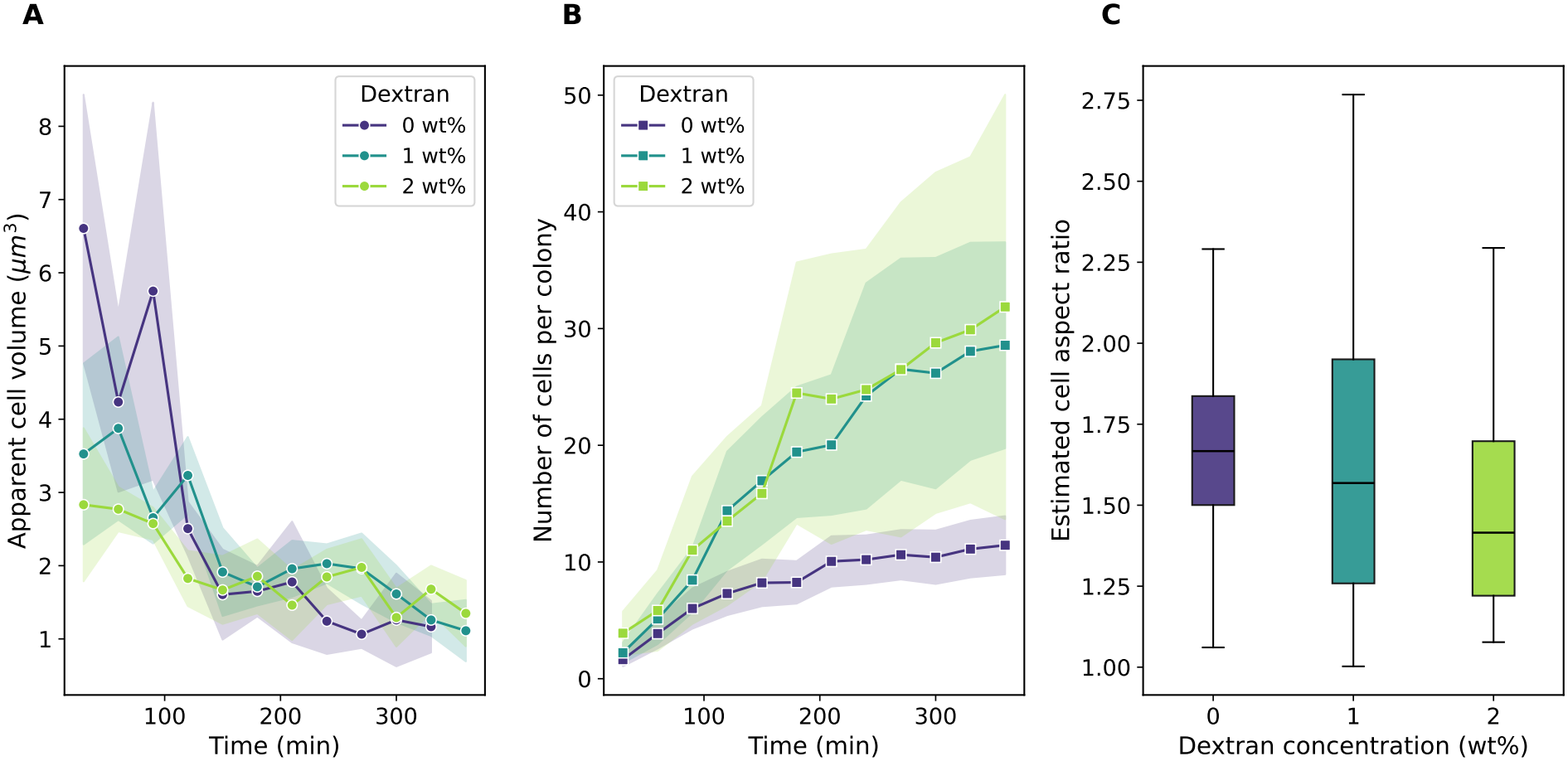
Cell-level microscopy data analysis. Purple, teal, and light green indicate gel formulations with 0, 1, and 2 wt% dextran concentrations, respectively. (**A**) and (**B**) Lines show the mean for each gel formulation and shaded regions the standard deviation across replicate measurements. (**A**) Apparent cell volume (in *µ*m^3^) as a function of time (in min). (**B**) Estimated number of cells per colony as a function of time (in min), obtained by dividing *V*_bright_ by the manually segmented mean cell volume for the corresponding gel formulation. (**C**) Boxplot of the cell aspect ratio for the corresponding gel formulation.

At the end of the experiment, in Fig. 5A, the different gel formulations occupy distinct regions of the solidity-volume plane, which highlights unique colony morphologies depending on the dextran concentration. Consistently, in Fig. 5B, increasing the dextran concentration leads to a dramatic decrease in the average solidity of the colonies at the end of the experiment. Precisely, while colonies in gel formulations with 0 wt% and 1 wt% dextran concentrations maintain high solidity (*i.e. S* = 0.67±0.05 and *S* = 0.60±0.09, respectively), those in the gel formulation with 2 wt% dextran exhibit a morphological transition to sparse clusters with a solidity falling to *S* = 0.21 ± 0.15. In Fig. 5C, gel formulations with distinct dextran concentrations show different results in terms of bright volume. Precisely, it is instead the 1 wt% and 2 wt% dextran conditions that exhibit similar values, (*i.e. V*_bright_ = 63.9±19.7 *µ*m^3^ and *V*_bright_ = 61.4±35.1 *µ*m^3^, respectively), compared to *V*_bright_ = 30.0 ± 6.5 *µ*m^3^ for 0 wt% dextran gels. Finally, Fig. 5D shows that the voxel-voxel distance distribution within a colony becomes wider with the increasing dextran concentration, in particular for the gel formulation with 2 wt% dextran concentration, which reveals that bacteria are able to explore the gel in this case. Overall, while the gel formulation with 1 wt% dextran concentration allows bacteria to grow colonies with a bright volume up to that of the gel formulation with 2 wt% dextran concentration, only the latter further enables the active exploration of the gel by bacteria, leading to higher voxel-voxel distance distribution within a colony. Together, these results highlight the complexity of the impact of the gel mechanical properties on bacteria proliferation and self-organisation, consistently with results from previous studies [42, 43].

**Figure 5:**
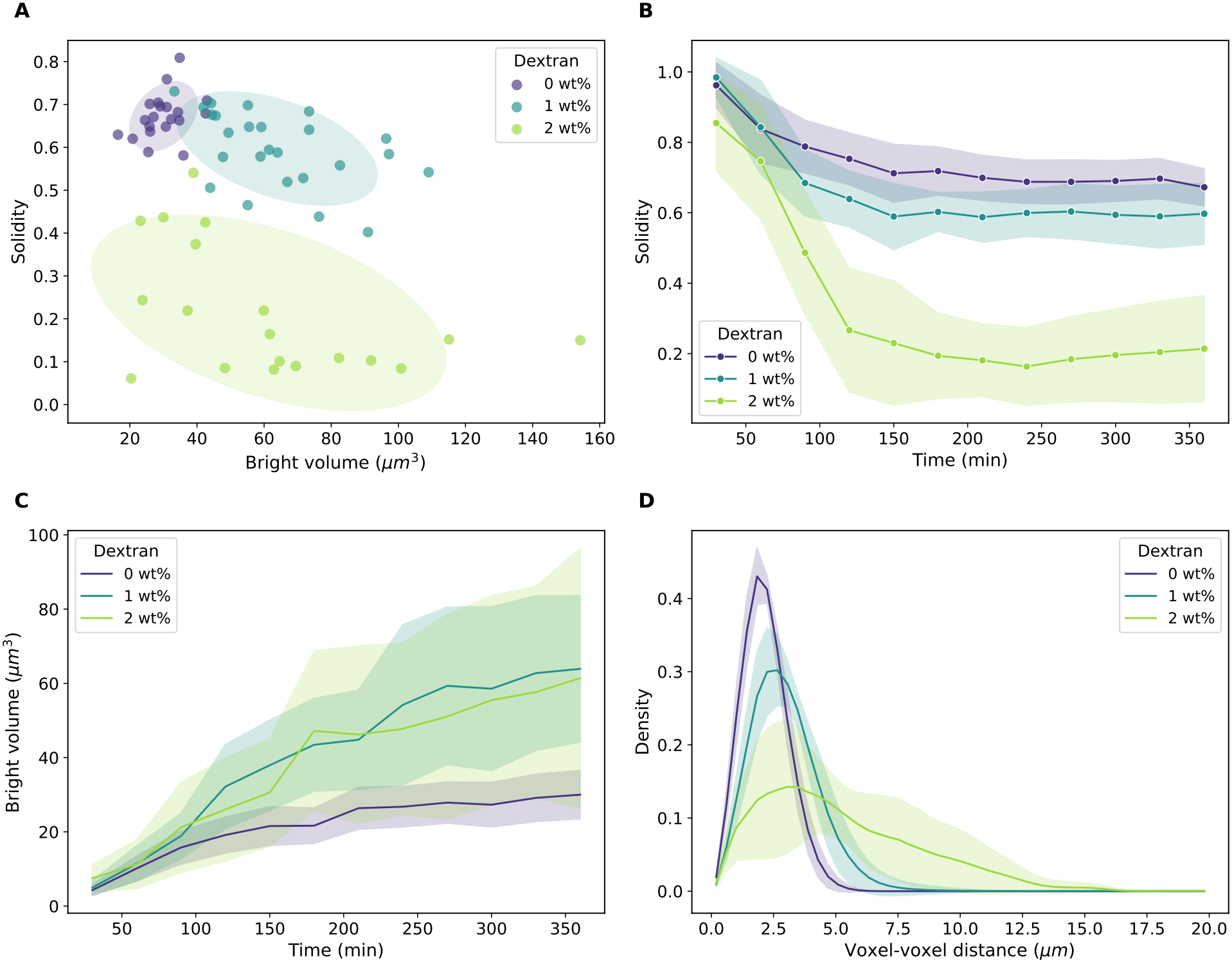
Colony-level microscopy data analysis. Purple, teal, and light green indicate gel formulations with 0, 1, and 2 wt% dextran concentrations, respectively. (**B-D**) Lines show the mean and shaded regions the standard deviation across replicate measurements. (**A**) Scatter plot of bacteria colonies in the solidity-volume plane, at 360 min. Points correspond to individually segmented colonies. Coloured ellipses indicate the empirical spread of each gel formulation. (**B**) Mean colony solidity as a function of time (in min). (**C**) Mean colony bright volume, *V*_bright_, (in *µ*m^3^) as a function of time (in min). (**D**) Voxel-voxel distance distribution (in *µ*m), at 360 min.

### 3.3 Building the numerical twin

#### 3.3.1 BacteriaShape plugin

To realistically simulate *E. coli* bacteria growth dynamics, we needed to ensure that the rod-shape morphology of such bacilli is conserved throughout the simulation. CC3D provides built-in plugins that can bias the cell morphology towards an elongated shape, for instance the LengthConstraint plugin aims at giving a favoured axis to the cell. However, this cell shape emerges from the stochastic voxel-copy process (see Section 2.2.2), such that the cell may transiently lose its favoured axis while exploring the energy landscape, making the plugin unable to accurately simulate rod-shaped bacilli such as *E. coli*. To address this limitation, we developed a new custom CC3D plugin, named BacteriaShape.

The cell shape is discretised at the voxel level using the occupancy of the lattice site *i*, *ϕ_i_* ∈ {0, 1}, while the target cell shape is similarly depicted using *ϕ_i_*^target^ ∈ {0, 1}. For the whole cell shape, we define the new Hamiltonian term, at the voxel level, as:

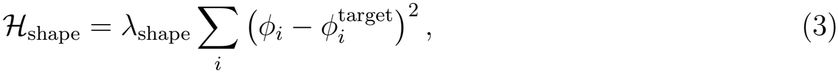

where *λ*_shape_ sets the intensity of the shape energy term. Since, at this stage, no specific target cell shape is assumed, H_shape_ can be applied to any geometry. The energy term of the cell shape must be evaluated at each voxel-copy attempt (see details of the Metropolis-Hastings algorithm in the Section 2.2.2). We choose to define the energy variation associated to the BacteriaShape plugin, ΔH_shape_, as follows:

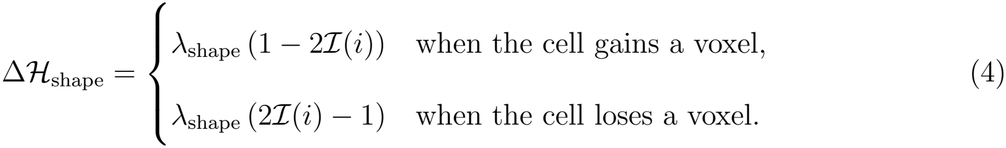

The indicator function I(*i*) equals 0 if the position of the selected voxel (*i.e.* the one that might change identity) is outside the target cell shape, and 1 otherwise. As illustrated in Fig. 6A, ΔH_shape_ penalises the gain of voxels from outside the target shape, and the loss of those from inside it, thereby enforcing the target shape. Hence, we define the target shape at the cell level, instead of defining it at the scale of the whole lattice, which is a major advantage in terms of computational cost.

**Figure 6:**
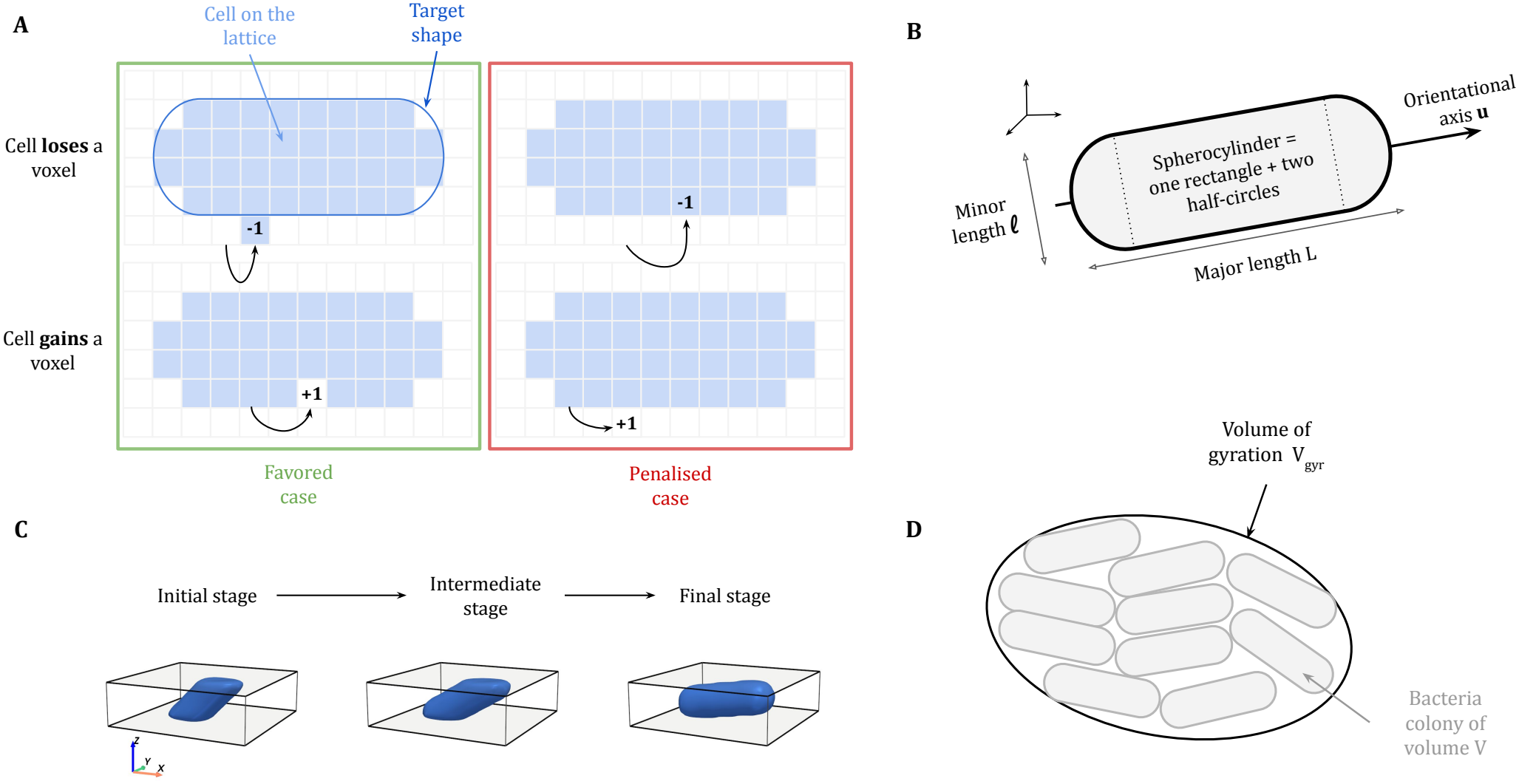
Geometrical definitions used in the BacteriaShape and ZenerMedium plugins. (**A, B, and D**) 2D schematic representations for graphical convenience. (**A**) Mechanism used to constrain the cell shape in `BacteriaShape`. Favoured voxel-copy attempts (left column): the cell loses a voxel outside the target shape (top) or the cell gains a voxel inside the target shape (bottom). Penalised voxel-copy attempts (right column): the cell loses a voxel inside the target shape (top) or the cell gains a voxel outside of the target shape (bottom). (**B**) Spherocylinder used as target rod shape in `BacteriaShape`. (**C**) Cell orientation update under geometrical constraints in `BacteriaShape`. (**D**) Bacteria colony of volume *V* and the equivalent ellipsoid of gyration volume, *V*_gyr_, used to define the medium deformation variable.

As shown in Fig. 6B, to simulate *E. coli* bacteria in 3D, we define the target shape as a sphero-cylinder consisting of a cylinder capped by two hemispheres. Each rod-like cell is parameterised with a major length, *L*, corresponding to the pole-to-pole distance, a minor length, *l*, corresponding to the rod width, and a unit vector **u** carrying the orientation of the major length in the 3D space. The indicator function, I, is evaluated by projecting the position of the selected voxel (taken relatively to the cell centre of mass) onto the orientational axis of the cell (carried by **u**) and testing whether the corresponding radial and axial coordinates lie inside the spherocylinder. Importantly, as shown in Fig. 6C, BacteriaShape ensures the re-alignment of the orientation of the 3D target spherocylinder based on the steric constraints undergone by the cell. This feedback feature allows re-aligning the orientational axis of the cell (carried by **u**) in order to realistically account for the steric constraints between cells and with the medium. For each cell, every *τ*_rot_ Monte Carlo steps, the plugin extracts the actual orientational axis through a symmetric Jacobi eigen-decomposition of the inertia tensor, and updates **u** accordingly. The sign of the new eigenvector is chosen such that **u** keeps a positive scalar product with its previous value, so that the propulsion direction persists between re-alignments. Moreover, we account for *E. coli* motility mode, which relies on succession of rotational reorientation and linear motion, also known as the run-and-tumble motion [44, 45]. At each re-alignment step of the bacteria, we account for limited stochastic fluctuations of the orientational axis (with an amplitude *ω*), while maintaining a rod-like shape. Finally, BacteriaShape makes use of the pre-existing ExternalPotential CC3D plugin, to apply a constant propulsion force onto the cells, which is aligned with **u** and has a magnitude *λ*_prop_.

#### 3.3.2 ZenerMedium plugin

Consistently with our rheological data analysis (see Section 3.1), we developed a new plugin, ZenerMedium, to simulate the mechanical properties of the gel, and the resulting constraints on bacteria. The growth of bacteria colonies implies the gel deformation, which in turn impacts on their growth. Importantly, instead of only considering the colony volume, which results in negligible mechanical effects, ZenerMedium specifically accounts for the spatial structure of the cell aggregates and their embedding inside the gel. For each colony, it hence operates as an energy constraint depending on *θ*(*t*), the volumetric strain, which is derived from the gyration tensor of the aggregated cells. The components of this gyration tensor **G**, a 3 × 3 symmetric matrix in 3D, are computed from the second spatial moments of all cell voxels in the colony. To map this tensorial quantity to a scalar volume, we assume the colony can be approximated by an ellipsoid with a gyration volume (see Fig. 6D), *V*_gyr_, dependent on the gyration tensor **G** as follows:

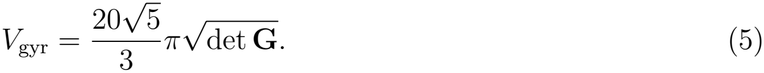

The volumetric strain *θ* is then defined as *θ*(*t*) = *V*_gyr_(*t*)*/V*_ref_ , where *V*_ref_ is the reference volume of the gel, *i.e.* the gel volume without the deformation resulting from the embedded bacteria colonies (see details in the Supplementary Information Section 11.5). We define the Hamiltonian term of the gel, H_medium_, to mimic the energy of a Zener material, combining permanent and a transient (*i.e.* Maxwell) elastic components. This Hamiltonian can hence be written as:

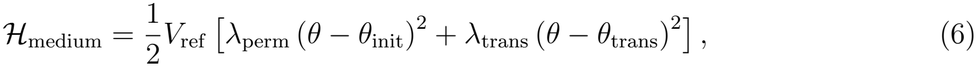

where *λ*_perm_ and *λ*_trans_ are the intensities of the permanent and transient elastic energy terms, respectively. While *θ*_init_ = *θ*(*t* = 0) is the initial volumetric strain, the transient volumetric strain *θ*_trans_(*t*) models the relaxation of the transient Maxwell component, which depends on the relaxed volume, *V*_trans_, as: *θ*_trans_(*t*) = *V*_trans_(*t*)*/V*_ref_ . It evolves towards the strain *θ*(*t*) following a first-order kinetics, with the stress-relaxation time of the Maxwell branch, *τ*_M_ = *η*_trans_*/G*_trans_, as follows:

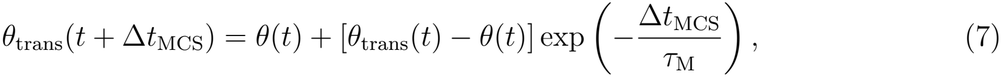

where Δ*t*_MCS_ is the physical time associated to one Monte Carlo step. At each voxel-copy attempt, accounting for the gyration tensor, **G**, ZenerMedium computes both the volumetric strain, *θ*(*t*), based on the current configuration of the whole system, and a virtual volumetric strain, *θ^′^*(*t*), that corresponds to what would be the new configuration if the attempt would be accepted. It therefore returns the energy variation ΔH_medium_ = H_medium_(*θ^′^*) − H_medium_(*θ*), and updates *θ*(*t*) after every accepted voxel copy. The transient strain, *θ*_trans_(*t*), is advanced once per Monte Carlo step, independently of the acceptance of voxel copies, preventing unphysical relaxation within a step. Independently of the acceptance of voxel copies, the transient strain, *θ*_trans_(*t*), is advanced at most once per Monte Carlo step to prevent supernumerary and unphysical relaxation steps.

#### 3.3.3 Modelling the colony growth and gel mechanics interplay

Our modelling approach relies on the two new custom plugins we developed, *i.e.* BacteriaShape and ZenerMedium. Using BacteriaShape, through the simulation, a cell either adopts the target shape or collapses and disappears as a result of the mechanical constraints imposed by its surrounding (*i.e.* the medium or other cells). To ensure cells can progressively adapt their volume by counter-balancing the mechanical constraints resulting from their encapsulation with an internal pressure associated to their growth dynamics, we additionally use the pre-existing Volume plugin. To be able to easily compare our simulation results to experimental data in the following steps (see Section 3.3.5), we designed an improved version of the Volume plugin, in which the Hamiltonian term associated to the volume *V* ^c^ of each cell is instead defined as follows:

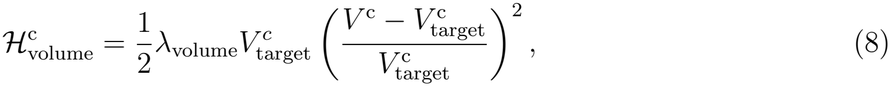

where *λ*_volume_ (*i.e.* the intensity associated to the cell volume *V* ^c^) is now comparable to a mechanical modulus of *E. coli* cells (see Section 3.3.4).

When a cell grows, by producing proteins and metabolites, it generates an internal pressure, that is balanced by the mechanical properties of both the encapsulating gel and neighbouring cells. Noticeably, we can choose *λ*_shape_ values (see Equation 3) sufficiently small such that *E. coli* cells maintain a rod-shape morphology through the simulation and the cell shape variations are negligible, unlike those associated to the cell volume. Hence, the balance of the colony growth and medium constraints is obtained by minimising the total mechanical energy, H_mech_, defined as: H_mech_ = H_volume_ + H_medium_, with 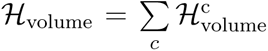 (see Equation 8) and H_medium_ as defined in Equation (6). Assuming that the gyration volume, *V*_gyr_, is equal to the colony volume *V* (*i.e.* the sum of the volumes for the *N* simulated cells), this minimisation returns an approximated expression for *V* , which depends on the target volume of the colony, *V*_target_, and the relaxed volume, *V*_trans_, as follows:

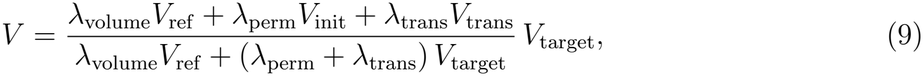

where *V*_init_ = *θ*_init_*V*_ref_ is the gyration volume of the initial single cell, negligible compared to *V*_target_ after the first divisions. For the parameter values that allow us to accurately reproduce the experimental data (see Section 3.3.5), the term *λ*_volume_*V*_ref_ strongly dominates all the other ones, such that the colony volume, *V* , closely follows the target volume of the colony, *V*_target_, throughout the simulation.

The mechanical behaviour predicted by Equation 9 relies on the approximation that the gyration volume, *V*_gyr_, is equivalent to the colony volume, *V* . To assess the limits of this assumption, we quantified the relative deviation between the gyration volume and the colony volume, averaged over the duration of each simulation and then over the 10 runs, *ε*_gyr_ = ⟨(*V*_gyr_ − *V* )*/V* ⟩*_t_*. A nonzero value is expected because colonies made of rod-shaped cells cannot form a perfectly filled ellipsoid, even in the compact case. In the compact colony regimes corresponding to gel formulations with 0 wt% and 1 wt% dextran concentrations, *ε*_gyr_ remains moderate, 29 ± 1% and 37 ± 1% (mean ± standard deviation over runs), respectively. This indicates that the gyration volume provides a reasonable numerical proxy for compact colonies, and its systematic overestimation is absorbed into the fitted gel reference volume *V*_ref_ , which is one of our free parameters (see Section 3.3.4). In contrast, in the gel formulation with 2 wt% dextran concentration, colonies are sparse and *V*_gyr_ primarily captures the spatial extension of the aggregate rather than its occupied volume. The deviation is consequently much larger, as *V*_gyr_ is about 4.4 times *V* . In this regime, the same model can still be used as an effective mechanical formalism, but the fitted value of *V*_ref_ should be understood as a renormalised scaling parameter rather than as a direct reference volume.

#### 3.3.4 Model calibration

Parameters of CC3D models are usually set to *ad hoc* values chosen to allow reproducing experimentally observed behaviours. Here, we instead aim at interpreting their physical meaning and exploit both our experimental results and the literature to calibrate the model.

We set the value of *V*_target_ to the mean PSF-corrected colony volume we extracted from our microscopy time series data (see the Sections 2.1.3 and 3.2.3). As we specify this value for each gel formulation, it intrinsically accounts for the influence of the gel mechanical properties on the bacteria growth dynamics. For the ZenerMedium parameters, we exploit our experimental results on the gel rheology (see the Sections 2.1.2 and 3.1.2), and assimilate *λ*_perm_ and *λ*_trans_ to the shear elastic moduli *G*_perm_ and *G*_trans_, respectively. This requires interpreting *V*_ref_ as a scaling parameter (see details in the Supplementary Information Section 11.5). Considering that a Monte Carlo step lasts one second of real time (*i.e.* Δ*t*_MCS_ = 1 s), the relaxation time of the transient branch in ZenerMedium is set to *τ*_M_ = *η*_trans_*/G*_trans_, computed from the fitted Zener parameters. In the Metropolis-Hastings algorithm that accounts for the various energy terms of the system (see Section 2.2.2), we set the Potts temperature to *T*_CC3D_ = 1, which implies that each energy term is dimensionless and must be interpreted as energy contributions measured in units of *k_B_T* , at *T* = 37*^◦^C*, the temperature at which we performed our experiments (see Section 2.1.3). Since volume and length parameters in CC3D are counted in dimensionless voxel units, we introduce a conversion factor between physical and CC3D cell volumes, *v*_0_, such that: 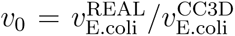, where the real volume of an *E. coli* cell is 1 *µm*^3^ [46]. It is furthermore associated to a typical length for the *in silico* representation of a physical cell, *ℓ*_0_, with *ℓ*_0_ = *v*^1*/*3^_0_. We set the mechanical modulus of the *E. coli* cells, *λ*_volume_, (see Equations 8 and 9) to 1 MPa, consistently with experimentally determined values of the Young modulus of *E. coli* cells [13, 26]. Analogously, in the BacteriaShape plugin, the magnitude of the propulsion force applied on cells, *λ*_prop_, is set to 1 pN, consistently with experimentally determined values of the average thrust force of *E. coli* cells [47]. Besides, the intensity of the shape energy term, *λ*_shape_, is fixed to 30 *k_B_T* , to ensure rod-shaped bacteria (see Section 3.3.3 for details), while the value of the minor length, *l*, of the simulated bacteria is arbitrarily fixed at 10*ℓ*_0_. The initial state of each simulation consists of a single spherocylindrical bacterium with major length *L* and minor length *l*, which mimics the experimental initial condition. During growth, cell division is triggered when an individual cell reaches twice its initial volume, after which the CC3D mitosis routine splits it into two daughter cells.

Since, as mentioned above, one second of real time corresponds to a Monte Carlo time step, to reproduce the 360 minutes of the microscopy acquisition, we performed simulations that last 21,600 Monte Carlo time steps. To set the lattice size, we must balance opposite constraints: i) allowing bacterial growth and avoiding boundary effects (*i.e.* bacteria touching the borders), which calls for increasing the lattice; and ii) minimising computational time, which calls for decreasing the lattice. Consequently, the lattice size in 3D varies from 96 × 96 × 96 voxels for compact conditions (*i.e.* gel formulations with 0 wt% and 1 wt% dextran concentrations), to 128 × 128 × 128 voxels for the highly dispersive case (*i.e.* the gel formulation with 2 wt% dextran concentration). For statistical robustness, 10 independent simulations were performed and averaged for each experimental condition.

While most model parameters are directly calibrated from our experiments or those reported in the literature, others are kept free, such that they are optimised for each gel formulation, to reproduce the experimentally observed behaviour. That is the case for the reference volume of the gel, *V*_ref_ (in the ZenerMedium plugin, see Section 3.3.2), as well as for the amplitude of the stochastic orientation fluctuations of the bacteria cells, *ω*, and the major length of the bacteria shape, *L* (in the BacteriaShape plugin, see Section 3.3.1).

#### 3.3.5 Reproducing and rationalising the experimental data

##### Fitting procedure

For each gel formulation, we aim at best fitting the solidity and the voxel-voxel distance distribution curves that we extracted (see Section 3.2.3) from the microscopy data we experimentally collected (see Section 2.1.3). To do so, for a given set of simulation parameter values, we define the total absolute error, L_total_, between the experimental and simulated curves, as follows:

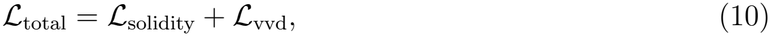

where L_solidity_ is the absolute error on the solidity time series and L_vvd_ the absolute error on the final voxel-voxel distance distribution. The error on the solidity time series, L_solidity_, is computed as the cumulated absolute error on the 12 experimental time points, and writes as:

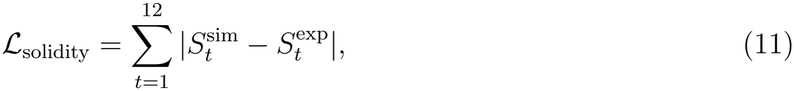

where *S*_*t*_^exp^ and *S*_*t*_^sim^ denote the mean experimental and simulated solidity at time *t*, respectively.

The error on the voxel-voxel distance distribution, L_vvd_, is computed at the end of the experiment (*t* =360 min), and writes as:

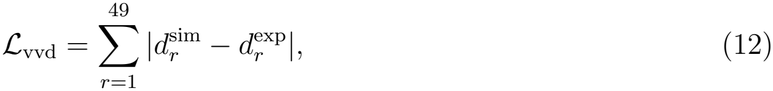

where *d*_*r*_^exp^ and *d*_*r*_^sim^ respectively denote the mean experimental and simulated probability density for the same voxel-voxel distance interval, whose center *r* takes 49 equally distributed values from 0.20 to 19.80 *µ*m. Our simulation approach being stochastic, the curves of both the solidity and the voxel-voxel distance distribution are obtained by averaging 10 independent simulation runs. Through a simulation run, the solidity is saved every 1,800 Monte Carlo steps to reproduce the duration between two microscopy acquisitions, while the voxel-voxel distance distribution is only recorded at the end of the simulation (*t* = 360 min). These quantities are computed from the simulated bacteria-hydrogel numerical twin following the same methods as we used for the experimental system (see Section 3.2.3).

To find the best fit, we aim at minimising the total absolute error, L_total_, by optimising the values of the simulation parameters that we keep free, following the same approach as we previously developed [48, 49, 50, 51]. These are: i) the reference volume of the gel, *V*_ref_ ; ii) the amplitude of the stochastic orientation fluctuations of the bacteria cells, *ω*; and iii) the major length of the bacteria shape, *L*. In practice, for each gel formulation, we first perform a sweep across the parameter space to evaluate the influence of the different free parameters on the simulation results, and identify ranges corresponding to low error values. It turns out that the reference volume of the gel, *V*_ref_ , controls the plateau value in the solidity time series, while both the amplitude of the stochastic orientation fluctuations of bacteria cells, *ω*, and the major length of the bacteria shape, *L*, instead influence the width of the voxel-voxel distance distribution. Next, owing to computing time, within the relevant parameter value ranges identified, we execute a grid search using: i) 6 values of *ω*, with a step of 0.1 rad; ii) 4 values for *L*, with a step of *ℓ*_0_; and iii) 10 values of *V*_ref_ , with steps of 5 × 10^4^ *v*_0_ for gel formulations with 0 wt% and 1 wt% dextran concentrations, and 10^6^ *v*_0_ for the 2 wt% dextran one, since *V*_ref_ strongly increases in the latter case.

#### Quantitative comparison of experimental and simulated results

To validate our numerical twin, we compare the morphological characteristics of *E. coli* colonies extracted from the microscopy data against the simulation results.

For each gel formulation, Fig. 7 shows a representative experimental colony mask (A) and a simulated colony (B) at *t* = 360 min, obtained as described in Sections 3.2.1 and 3.2.3. It highlights the morphological changes of the colonies depending on the mechanical constraints resulting from the embedding gel, with a compact colony for gel formulations with 0 wt% and 1 wt% dextran concentrations, and a sparse one for the case of 2 wt% dextran concentration. To ease visualisation, the corresponding simulation results are also displayed.*[AR: I would remove that sentence]* Noticeably, for each gel formulation, the numerical twin successfully captures the distinct colony morphologies experimentally observed. *[AR: Nope, for a given gel formulation, a given morpho. Or for all gel formulations the distinct colony morpho]* Precisely, as the colony volume, *V* , closely follows the input parameter target volume, *V*_target_, the predictive strength of the model lies in its ability to determine how bacteria are spatially organised under the mechanical constraints of the embedding gel.

**Figure 7:**
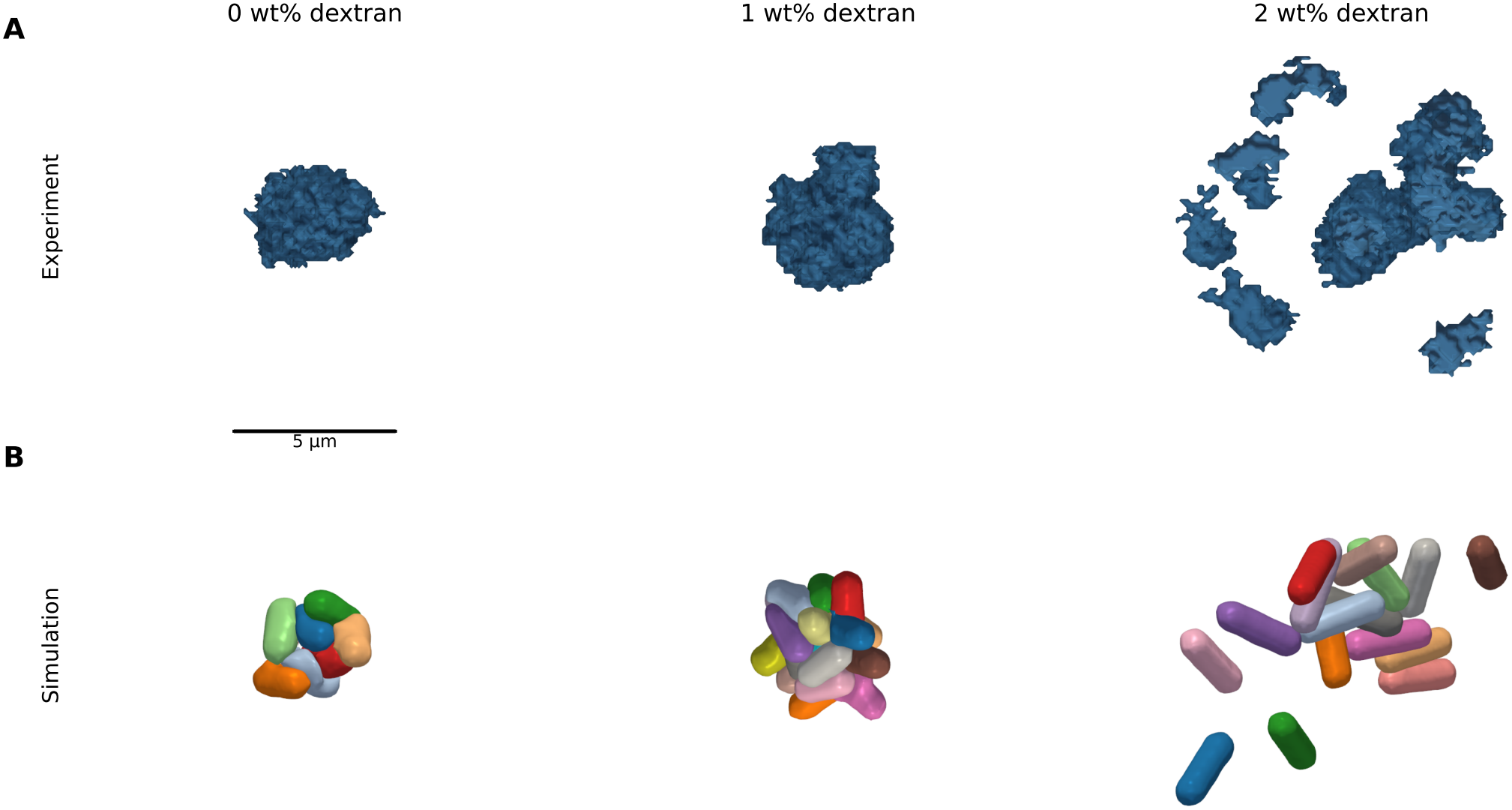
Representative experimental and simulated 3D bacteria colonies. The columns correspond to gel formulations with 0 wt%, 1 wt%, and 2 wt% dextran concentrations, from left to right. All panels are displayed at the same scale, indicated by the 5 *µ*m scale bar. (**A**) 3D surface rendering of binary colony masks extracted from confocal microscopy stacks, at 360 min. (**B**) 3D surface rendering of a simulated bacteria colony, at 360 min, with individual colouring of the cells.

To quantitatively characterise the spatial distribution of the cells, in Fig. 8, we focus on both the solidity and the voxel-voxel distance distribution parameters, defined in Section 3.2.3.

**Figure 8:**
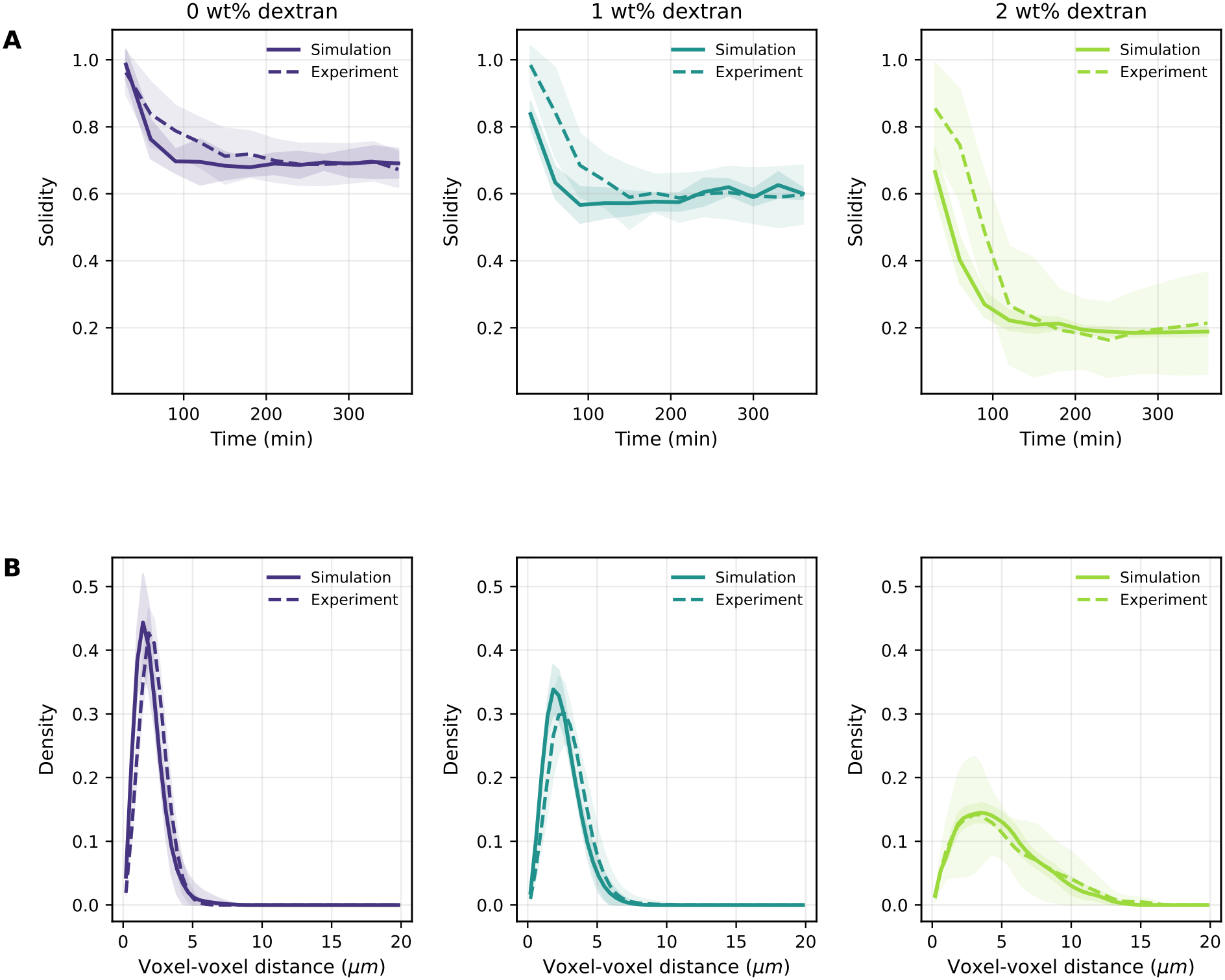
Comparison between experimental and simulated colony-level observables. From left to right columns: purple, teal, and light green indicate gel formulations with 0, 1, and 2 wt% dextran concentrations, respectively. For each gel formulation, 10 simulation repeats were performed, such that solid lines show means and shaded regions the standard deviation across repeats. Dashed lines show experimental means. (**A**) Solidity as a function of time (in min). (**B**) Distribution of the voxel-voxel distances (in *µ*m), at 360 min.

In panel A, for the three gel formulations, we observe that the solidity decreases through time, with first a sharp drop from time *t* = 0 min to *t* = 150 min, which is followed by a stabilisation phase. While this common pattern illustrates the tendency of cells to migrate away from their colony of origin as it grows, the limit value towards which the solidity stabilises at the end of the experiment (*i.e. t* = 360 min) clearly confirms the observations of Figs. 3 and 7. Precisely, colonies embedded in gels with 0 wt% and 1 wt% dextran concentrations maintain a high average solidity value (*i.e.* ca. 0.7 and ca. 0.6, respectively) indicating compact growth, whereas the ones in gels with 2 wt% dextran concentration exhibit a decrease in solidity, to ca. 0.2. Importantly, for the three gel formulations, both this common profile and the limit values of the solidity experimentally observed are accurately reproduced by the numerical twin.

In panel B, at the end of the simulation (*i.e. t* = 360 min), the voxel-voxel distance distribution also shows a common profile for the three gel formulations, each forming a peak. While this peak is very narrow and clearly localised at low distances (*i.e.* ca. 3 *µ*m) for gel formulations with 0 wt% and 1 wt% dextran concentrations, it drastically drops in intensity (*i.e.* down to ca. 0.14) and widens for the one with 2 wt% dextran concentration, in agreement with the typical colony morphologies (*i.e.* compact *versus* sparse). Importantly, once again, our numerical twin is able to faithfully reproduce the experimental results.

### Results interpretation

Reproducing our experimental results with our bacteria-hydrogel numerical twin required tuning the gel reference volume, *V*_ref_ , which acts as a scaling factor bridging macroscopic rheology and local confinement experienced by bacteria (see more details on *V*_ref_ in the Supplementary Information Section 11.5). Specifically, *V*_ref_ increases with the dextran concentration, from ca. 1.3 × 10^3^ *µ*m^3^, to ca. 1.8 × 10^3^ *µ*m^3^, and ca. 5.2 × 10^4^ *µ*m^3^, at 0 wt%, 1 wt%, and 2 wt%, respectively. A larger *V*_ref_ reduces the energy term of the gel H_medium_, thereby favouring the motion of bacteria through the gel, and the resulting colony expansion, despite the encapsulation, as can be seen for the gel formulation with 2 wt% dextran concentration. Crucially, varying *V*_ref_ alone was insufficient to fully reproduce the colony morphology differences across the three gel formulations. The optimisation of *ω*, the amplitude of the stochastic orientation fluctuations applied to each rod-shaped bacteria cell at every alignment step, was also required. In contrast to *V*_ref_ , *ω* decreases with the dextran concentration, from 1.7 rad, to 0.9 rad, and 0.5 rad, for gel formulations with 0 wt%, 1 wt%, and 2 wt% dextran concentrations, respectively. These fitted values of *ω* suggest that, under strong mechanical constraints (*i.e.* for gel formulations with 0 wt% and 1 wt% dextran concentrations), bacteria must rely more heavily on reorientation events to explore and rearrange within their confined environment. In contrast, when the gel softening allows for more persistent linear motion (*i.e.* for gel formulation with 2 wt% dextran concentration), the need for strong bacteria reorientation decreases. Biologically, this is consistent with the known behaviour of *E. coli* cells in porous and viscoelastic media, where, respectively, obstacles and entrapment lead to prolonged trapping phases during which cells reorient themselves owing to their flagella [52, 53]. Such a dynamics, in which bacteria reorientation dominates and becomes the primary mechanism for the cells to escape trap and to change direction, has been described as the hop-and-trap regime [31]. Our results thus indicate that our numerical twin faithfully captures the transition of the cell motility regime, from being dominated by reorientation in gel formulations with 0 wt% and 1 wt% dextran concentrations, to being governed by linear motion in the case of the 2 wt% dextran concentration.

Finally, the optimisation of the major length parameter, *L*, and consequently of the bacteria aspect ratio, *L/l*, was also necessary to quantitatively reproduce the colony morphologies experimentally observed across gel formulations. We found that the aspect ratio, *L/l*, slightly increases with the dextran concentration, from 1.5, to 1.7, and 1.8, in gel formulations with 0 wt%, 1 wt%, and 2 wt% dextran concentrations, respectively. These values lie within one standard deviation of the cell aspect ratios measured in Fig. 4C and are therefore consistent with our microscopy data. This trend of the free simulation parameter *L/l* is therefore consistent with the values of the cell aspect ratio we independently extracted from our microscopy data (see Section 3.2.2). It also indicates that the gel encapsulation affects the cell geometry, such that the lowest aspect ratios are correlated to the strongest values of the gel permanent shear elastic modulus, *G*_perm_. This mechanical regulation of the cell shape inferred from the simulations is directly supported by the experimental results of Kandemir et al. [17], which show that encapsulating *E. coli* cells with an elastic medium strongly reduces their elongation during growth and division. While we are able to observe these features for individual cells, thanks to the resolution of both our microscopy and simulation results, they are also consistent with the experimental investigations carried on at the scale of entire colonies, in which bacteria colonies were reported as shrinking due to encapsulation [12, 54]. Together, these results demonstrate that the mechanical constraints exerted by the LB medium-agarose-dextran gel do not only *[AR: I would remove the only because they do not act at all like a passive barrier]* act as a passive physical barrier but strongly affect *E. coli* cells, first, their motility regime (reorientation *versus* linear motion), second, their elongation, which are key properties to fully reproduce and explain the observed transition from compact to sparse colony morphologies.

## 4 Conclusion

Cell growth under mechanical constraints is constitutive in a variety of biological systems, ranging from morphogenesis, to tumour development, and biofilms formation. Engineered living materials (ELMs), in which genetically modified bacteria are encapsulated within hydrogel matrices, also intrinsically rely on this complex dynamical balance. While they hold considerable promise for applications ranging from environmental monitoring to smart bioprocessing and drug delivery, the impact of the encapsulating matrix on the cell proliferation and migration properties has remained elusively characterised, constituting a major bottleneck in ELM design. Current development cycles are largely based on trial and error approaches, which are typically long and costly, precisely because no realistic predictive framework exists to support experimental endeavours. Specifically, it is required to simultaneously account for single-cell behaviour, matrix mechanics, and the constraints resulting from bacteria growth, within a unified and experimentally grounded model. We have hence developed the first data-driven numerical twin of a bacteria-hydrogel ELM, based on a Cellular Potts Model. Within the CC3D framework, we have built two new plugins, to capture the features of bacteria-hydrogel ELMs: i) BacteriaShape, which enforces a realistic rod-like geometry on individual cells, accounts for their reorientation dynamics, and enables active propulsion through a force aligned with each cell’s orientational axis; and ii) ZenerMedium, which models the gel as a Zener viscoelastic material by introducing a novel energy term, based on the gyration tensor of the embedded cell colony. The numerical twin is directly and quantitatively parametrised using two complementary experimental datasets that we collected: i) 3D time-lapse confocal microscopy of *E. coli* colonies growing in LB medium-agarose-dextran gels, and ii) rheological characterisation of these same gel formulations. Fitting the experimental creep recovery curves of the gel matrix led us to choose the Zener rheological model, since it outperformed the theoretical predictions we obtained for the Kelvin-Voigt, Maxwell, and Burgers models, consistently with previous studies [28, 36, 37]. Importantly, most parameters of the numerical twin are not chosen *ad hoc*: the shear elastic moduli, *G*_perm_ and *G*_trans_, and the relaxation time, *τ*_M_, are set from the fit of our creep recovery data, and the mechanical modulus of the cells, *λ*_volume_, and their thrust force, *λ*_prop_, are taken from the literature [13, 26, 47]. The target colony volume, *V*_target_(*t*), is prescribed from microscopy, *λ*_shape_ and *l* are fixed by numerical considerations, and three parameters, *V*_ref_ , *ω*, and *L*, are fitted for each gel formulation.

Our experimental characterisation reveals a morphological transition of *E. coli* colonies embedded in LB medium-agarose-dextran gels, depending on the dextran concentration. For gel formulations with 0 wt% and 1 wt% dextran concentrations, colonies remain compact, whereas for the one with 2 wt% dextran concentration they become sparse. This transition is reflected by both the decrease of the colony solidity and the widening of the voxel-voxel distance distribution. Besides, the rheological analysis shows that dextran changes the mechanical properties of the gel such that the storage modulus at the LVR limit increases. When modelling the gel as a Zener material, the permanent shear elastic modulus, *G*_perm_, decreases with the dextran concentration, whereas the transient modulus, *G*_trans_, and the Maxwell time, *τ*_M_, increase, indicating that dextran makes the gel easier to deform under mechanical load. The sum of the permanent and transient moduli varies only moderately and is comparable to the storage modulus at the strains reached in the creep experiments. Together, these highlight the complex interaction between the bacteria growth dynamics and the mechanical properties of the encapsulating matrix, leading to the morphological transition of the *E. coli* colonies.

When quantitatively calibrated with values extracted from our experiments or the literature, or using optimised ones, our numerical twin of bacteria-hydrogel ELMs is able to reproduce this transition from compact to sparse colonies. Noticeably, the parameter values inferred when fitting the 3D time-lapse confocal microscopy data of *E. coli* colonies with our numerical twin simulations are fully consistent with the experimental data analysis. Moreover, these values provide new insights on the properties of *E. coli* cells grown under mechanical constraints. First, the reference volume of the gel, *V*_ref_ , increases with the dextran concentration, which, together with the decrease in permanent shear elastic modulus of the gel, *G*_perm_, reduces the energy cost for colony expansion.

In our simulations, this lower Hamiltonian term enables further exploration of this softer medium by the bacteria. Second, the amplitude of the stochastic orientation fluctuations of the bacteria cells, *ω*, decreases with the dextran concentration. It reflects the transition of the bacteria motion regime from being dominated by reorientation due to strong confinement (for gel formulations with 0 wt% and 1 wt% dextran concentrations) to being governed by linear motion (for the gel formulation with 2 wt% dextran concentration). This result from our numerical twin is also consistent with the hop-and-trap regime reported in the literature, during which *E. coli* cells adopt a rotational strategy to escape from traps [52, 53, 31]. Third, our numerical twin predicts that the major length of the bacteria, *L*, reduces with the mechanical constraints. In agreement with experimental findings reported in the literature [17], this result highlights how cell elongation is affected by encapsulation. Overall, these three parameters provide the main biophysical insights from the numerical twin. They reveal that the mechanical confinement does not only affect the space reachable by the bacteria for their proliferation, but also their motility regime and elongation dynamics. As a consequence, the gel appears to act not merely as a passive physical barrier or a simple growth limiter, but as a mechanical regulator of bacterial organisation, by coupling gel matrix viscoelasticity, bacteria cell shape, and motility into the emergent colony morphology.

Overall, this work delivers a calibrated mechanistic framework that links gel formulation parameters to bacteria colony behaviour, a first step towards informing the rational design of encapsulation conditions and shortening the trial-and-error development cycles typical of ELM optimisation. Our framework also forms a flexible tool to study fundamental biophysics and cell mechanics properties for microbial growth in mechanically constrained environments, which can be smoothly extended to other cell types or loading conditions. Eventually, the two plugins we developed (*i.e.* BacteriaShape and ZenerMedium) are publicly available and directly serve the CC3D and CPM communities. They extend the software’s range of application to rod-shaped bacteria and viscoelastic bulk media, and are complemented with a new calibration methodology that bridges macroscopic rheological measurements to simulation parameters.

Several extensions of this work could be envisioned. For instance, we could modify the current global formulation of the volumetric strain, based on the gyration tensor of the whole bacteria colony, with a local formulation that would resolve spatial gradients of stress and strain within the gel. Such a development would enable the modelling of local matrix fracturing, anisotropic viscous drag, and heterogeneous confinement experienced by individual cells at the colony periphery, but would require a substantially different numerical architecture and higher-resolution local deformation measurements. Additional experiments could also constrain the two *[AR: of 2 of the three (as far as I understand there are 3]* free parameters of the numerical twin, *V*_ref_ and *ω*. Local tracking of gel deformations around colonies (*e.g. via* embedded fluorescent tracers), together with Large-Amplitude Oscillatory Shear (LAOS) or non-linear rheology, would test whether the jump of *V*_ref_ at 2 wt% dextran reflects local deformation of the gel, and would guide the inclusion of plasticity in ZenerMedium. Direct measurements of bacteria reorientation dynamics under varying confinement would similarly be compared to *ω*. Beyond these potential developments, our work constitutes a first step towards broader applications, including the modelling of bacteria-responsive ELMs in which colony morphology is coupled to gene expression, protein production, or biosensing functions.

## 6 Acknowledgment

GD: wrote the manuscript and its revised version equally with AR, on the basis of a draft prepared by himself, with some contribution of SS on Section 2.1.3 and RL on Section 2.1.2. He performed the entire experimental data analysis, curated and managed the raw experimental data, performed the entire computational work, conceived the physico-mathematical model, implemented the model calibration, analysed the simulation results, ensured the open source and FAIR release of the simulation framework and outcomes, and produced all the figures. JA: acquired the set of microscopy data with the technical support of CND. TBLB: contributed the the open source and FAIR release of the simulation framework and outcomes together with GD. CND: supported the acquisition of the microscopy data performed by JA. SS: supervised the experimental work related to the microscopy data acquisition, and wrote the corresponding Section 2.1.3. RL: designed all the experimental work related to the gel preparation and characterisation, performed all the related experiments, and wrote the corresponding Section 2.1.2. AR: administrated the project, designed the study together with GD, RL, and SS, provided computational resources, supervised the computational work, and obtained the funding for the projects PREDIG, OptiCellu, and EtransColi that she all coordinates. Equally with GD, she wrote the content of the manuscript and its revised version, on the basis of a draft prepared by GD, with some contribution of SS on Section 2.1.3 and RL on Section 2.1.2.

## 7 Author contributions

**Conceptualisation** Gabriel David, Shrikrishnan Sankaran, Rafael Libanori, and Adélaïde Raguin

**Data Curation** Gabriel David

**Formal Analysis** Gabriel David

**Funding Acquisition** Adélaïde Raguin

**Investigation** Gabriel David, Jagjot Arora, and Cao Nguyen Duong

**Methodology** Gabriel David

**Project Administration** Adélaïde Raguin

**Resources** Shrikrishnan Sankaran, Rafael Libanori, and Adélaïde Raguin

**Software** Gabriel David and Thierry Bonnabaud La Bruyère

**Supervision** Shrikrishnan Sankaran, Rafael Libanori, and Adélaïde Raguin

**Validation** Gabriel David

**Visualisation** Gabriel David

**Writing – Original Draft Preparation** Gabriel David, Shrikrishnan Sankaran, Rafael Libanori, and Adélaïde Raguin

**Writing – Review & Editing** Gabriel David, Shrikrishnan Sankaran, Rafael Libanori, and Adélaïde Raguin

## 9 Correspondence

The corresponding author is Adélaïde Raguin. Mail info

## 10 Data availability

The microscopy and rheological data, the code of the CompuCell3D plugins, and the scripts allowing for reproducing the simulations and the paper figures can be found on GitHub.

## 11 Supplementary Information

### 11.1 List of symbols

|  |  |
|---|---|
| *γ*(*t*) | Shear strain as a function of time |
| *σ*<sub>0</sub> | Applied shear stress in creep recovery experiments |
| *t*<sub>release</sub> | Time at which the applied stress is released |
| *G*′ | Storage modulus measured during amplitude sweep experiments |
| *G*″ | Loss modulus measured during amplitude sweep experiments |
| *G*<sub>1</sub> | Instantaneous shear elastic modulus in the Maxwell model or component |
| *η*<sub>1</sub> | Shear viscosity in the Maxwell model or component |
| *G*<sub>2</sub> | Delayed shear elastic modulus in the Kelvin-Voigt model or component |
| *η*<sub>2</sub> | Shear viscosity in the Kelvin-Voigt model or component |
| *τ*<sub>2</sub> | Retardation time in the Kelvin-Voigt model or component |
| *G*<sub>perm</sub> | Permanent shear elastic modulus in the Zener model |
| *G*<sub>trans</sub> | Transient shear elastic modulus in the Zener model |
| *η*<sub>trans</sub> | Shear viscosity in the Zener model |
| *τ*<sub>ret</sub> | Creep retardation time of the Zener model |
| *τ*<sub>M</sub> | Stress relaxation time of the Maxwell branch of the Zener model |
| *ϕ*<sub>el</sub> | Fraction of instantaneous elastic recovery in creep recovery experiments |
| *ϕ*<sub>ve</sub> | Fraction of viscoelastic recovery in creep recovery experiments |
| *ϕ*<sub>pl</sub> | Fraction of plastic deformation in creep recovery experiments |
| *μ*<sub>signal</sub> | Mean brightness of foreground regions in microscopy images |
| *μ*<sub>noise</sub> | Mean brightness of background regions in microscopy images |
| *σ*<sub>noise</sub> | Standard deviation of background brightness in microscopy images |
| *V*<sub>voxel</sub> | Physical volume of one voxel in the 3D microscopy images |
| *V*<sub>bright</sub> | Bright volume of a segmented colony of bacteria |
| *V*<sub>CH</sub> | Convex hull volume of a segmented colony of bacteria |
| *S* | Solidity of a segmented colony of bacteria, defined as *V*<sub>bright</sub>/*V*<sub>CH</sub> |
| ⟨*N*(*t*)⟩ | Estimated average number of cells per colony at time *t* |
| ℋ<sub>CC3D</sub> | CC3D Hamiltonian |
| ℋ<sub>volume</sub> | Hamiltonian term associated to the control of cell volume |
| ℋ<sub>surface</sub> | Hamiltonian term associated to the control of cell surface |
| *λ*<sub>surface</sub> | Intensity of the surface term |
| *S*<sub>target</sub> | Target surface value in the surface term |
| ℋ<sub>length</sub> | Hamiltonian term associated to the control of cell length |
| ℋ<sub>contact</sub> | Hamiltonian term associated to the control of cell contact affinity |
| Δℋ | Variation of system energy before and after the voxel-copy attempt |
| *T*<sub>CC3D</sub> | Potts temperature used in CC3D simulations |
| *ϕ*<sub>*i*</sub> | Occupancy of lattice site *i* by the current cell shape |
| *ϕ*<sub>*i*</sub><sup>target</sup> | Occupancy of lattice site *i* by the target cell shape |
| ℋ<sub>shape</sub> | Hamiltonian term associated to the BacteriaShape control of cell shape |
| *λ*<sub>shape</sub> | Intensity of the shape energy term |
| Δℋ<sub>shape</sub> | Energy variation associated to the BacteriaShape plugin |
| ℐ(*i*) | Indicator of whether lattice site *i* lies inside the target cell shape |
| *L* | Major length of the bacteria cell |
| *l* | Minor length of the bacteria cell |
| **u** | Unit vector carrying the 3D orientation of the major length |
| *τ*<sub>rot</sub> | Period between two reorientation events for a bacteria cell |
| *ω* | Amplitude of the stochastic orientation fluctuations of the bacteria cell |
| *λ*<sub>prop</sub> | Magnitude of the propulsion force applied to the bacteria cell |
| **G** | Gyration tensor of the cell system in CC3D |
| *V*<sub>gyr</sub> | Gyration volume of the equivalent ellipsoid of the bacteria cell system |
| *V*<sub>ref</sub> | Reference volume of the gel |
| *θ*(*t*) | Volumetric strain defined as *V*<sub>gyr</sub>/*V*<sub>ref</sub> |
| *θ*<sub>init</sub> | Initial volumetric strain |
| *θ*<sub>trans</sub> | Transient volumetric strain variable of the ZenerMedium plugin |
| ℋ<sub>medium</sub> | Hamiltonian term of the gel |
| *V*<sub>trans</sub> | Relaxed volume in the ZenerMedium plugin |
| *λ*<sub>perm</sub> | Intensity of the ZenerMedium permanent elastic energy term |
| *λ*<sub>trans</sub> | Intensity of the ZenerMedium transient elastic energy term |
| Δℋ<sub>medium</sub> | Energy variation associated to the ZenerMedium plugin |
| ℋ<sub>mech</sub> | Total mechanical energy |
| *V*<sup>c</sup> | Volume of the bacteria cell *c* |
| *V*<sub>target</sub><sup>c</sup> | Target volume of the bacteria cell *c* |
| *λ*<sub>volume</sub> | Intensity of the volume energy term |
| *V* | Colony volume in CC3D |
| *V*<sub>target</sub> | Target volume of the colony |
| *ε*<sub>gyr</sub> | Relative error between gyration volume and colony volume in CC3D simulations |
| Δ*t*<sub>MCS</sub> | Physical time associated to one Monte Carlo step |
| *T* | Experimental temperature |
| *k*<sub>*B*</sub> | Boltzmann constant |
| *v*<sub>0</sub> | Conversion factor between physical and CC3D cell volumes |
|  | As a consequence, physical volume of a CC3D voxel |
| ℓ<sub>0</sub> | Typical length for the *in silico* representation |
|  | Physical length of a CC3D voxel edge |
| ℒ<sub>total</sub> | Total absolute error between the experimental and simulated curves |
| ℒ<sub>solidity</sub> | Absolute error on the solidity time series |
| ℒ<sub>vvd</sub> | Absolute error on the final voxel-voxel distance distribution |
| *S*<sub>*t*</sub><sup>exp</sup> | Experimental mean solidity at time point *t* |
| *S*<sub>*t*</sub><sup>sim</sup> | Simulated mean solidity at time point *t* |
| *d*<sub>*r*</sub><sup>exp</sup> | Experimental voxel-voxel distribution amplitude for distance bin *r* |
| *d*<sub>*r*</sub><sup>sim</sup> | Simulated voxel-voxel distribution amplitude for distance bin *r* |
| *ν* | Poisson coefficient of the gel |
| *c*(*ν*) | Correction factor linking shear and bulk moduli |

### 11.2 List of abbreviations

2D: Two-dimensional
3D: Three-dimensional
CC3D: CompuCell3D
CPM: Cellular Potts Model
ELM: Engineered Living Material
LB: Luria Broth
LSM: Laser Scanning Microscope
MCS: Monte Carlo Step
PSF: Point Spread Function
VVD: Voxel-Voxel Distance distribution

### 11.3 Rheological models for a viscoelastic material

In the Maxwell framework, the predicted shear strain, *γ*_Maxwell_(*t*), under a constant shear stress, *σ*_0_, applied between *t* = 0 and *t* = *t*_release_ is given by:

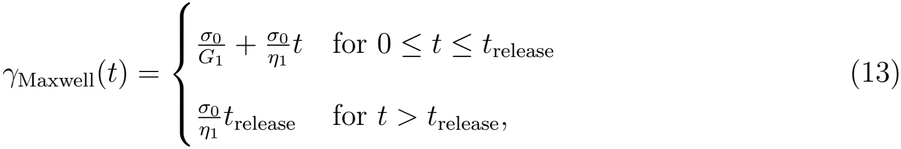

where *G*_1_ is the instantaneous shear elastic modulus and *η*_1_ the shear viscosity.

In the Kelvin-Voigt framework, the predicted shear strain, *γ*_KV_(*t*), under a constant shear stress, *σ*_0_, applied between *t* = 0 and *t* = *t*_release_ is given by:

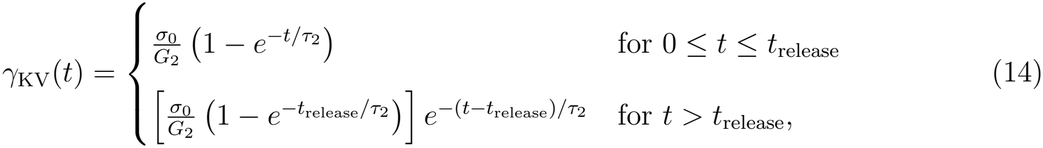

where *G*_2_ is the delayed shear elastic modulus and *τ*_2_ = *η*_2_*/G*_2_ the retardation time involving the shear viscosity *η*_2_.

The Burgers model combines Maxwell and Kelvin-Voigt elements in series such that this four-parameter model accounts for instantaneous elasticity, delayed viscoelasticity, and viscous flow. Precisely, in the Burgers framework, the predicted shear strain, *γ*_Burgers_(*t*), under a constant shear stress, *σ*_0_, applied between *t* = 0 and *t* = *t*_release_ is given by:

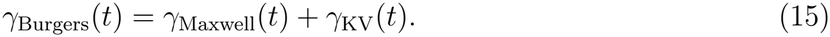

The Zener model we consider (also called Standard Linear Solid model) consists of a permanent spring, *G*_perm_, in parallel with a Maxwell element having both a transient shear elastic modulus, *G*_trans_, and a shear viscosity, *η*_trans_. Precisely, in the Zener framework, the predicted shear strain, *γ*_Zener_(*t*), under a constant shear stress, *σ*_0_, applied between *t* = 0 and *t* = *t*_release_ is given by:

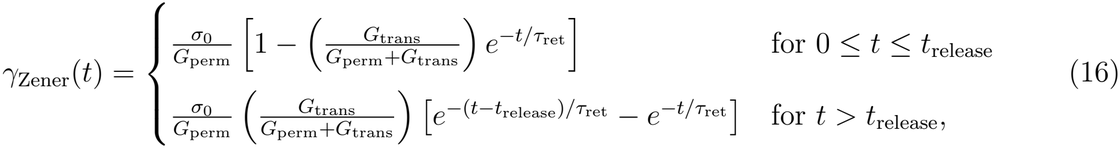

where the creep retardation time is 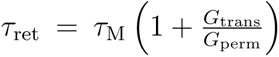, with *τ*_M_ = *η*_trans_*/G*_trans_ the stress-relaxation time of the Maxwell branch.

### 11.4 Typical profile of a creep recovery curve

**Figure 9:**
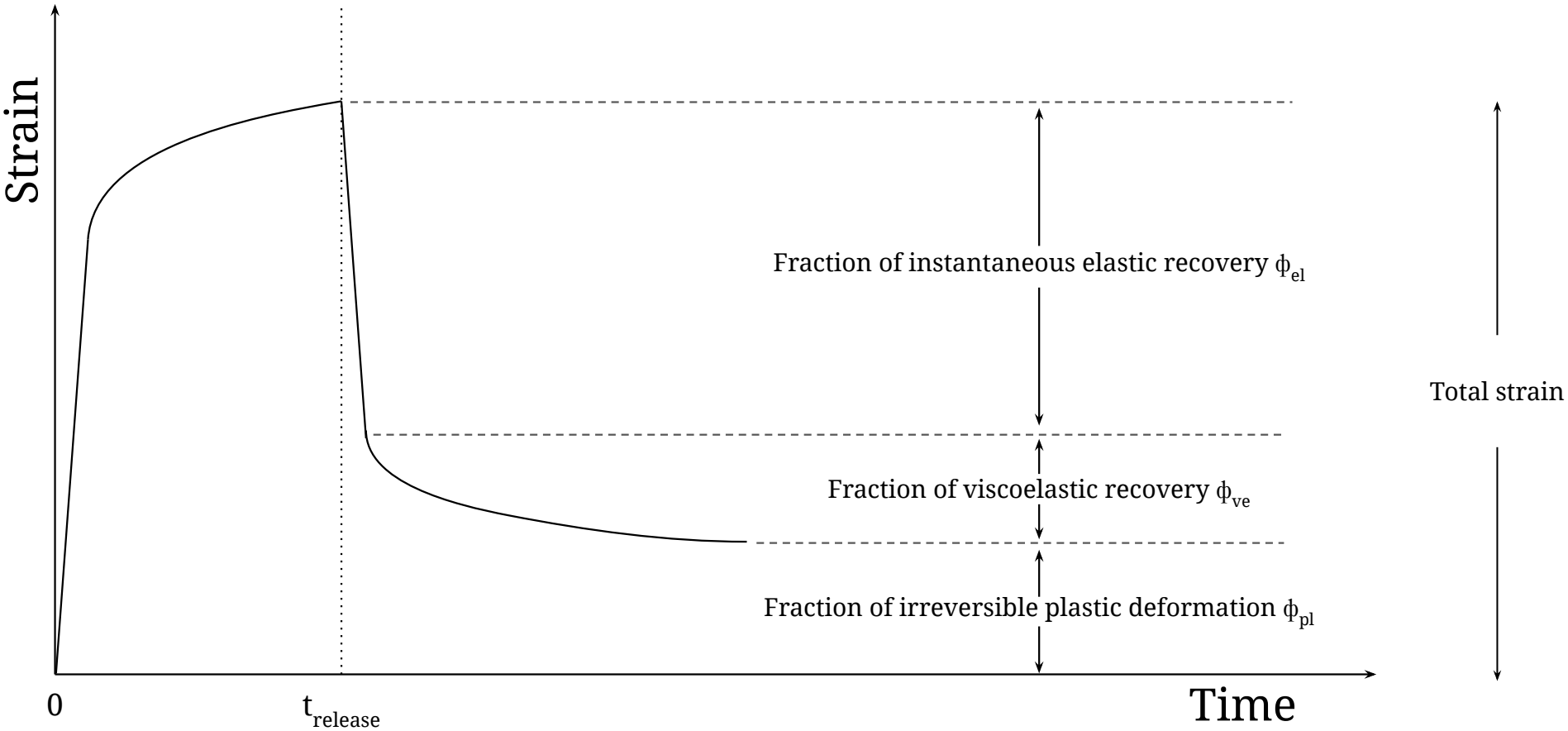
Definition of the components in creep recovery experiments. Schematic curve of the strain (y-axis) through time (x-axis) during a creep recovery experiment. The vertical dotted line indicates the release time, *t*_release_. Dashed horizontal lines indicate the strain levels used to separate instantaneous elastic recovery, viscoelastic recovery, and plastic deformation components.

### 11.5 Interpretation of *V*_ref_

The rheological measurements performed in this work probe the shear response of the gel and therefore provide shear elastic moduli, *G*_perm_ and *G*_trans_, whereas the ZenerMedium plugin is formulated as a volumetric energy term because bacterial growth mainly imposes a volumetric expansion of the surrounding matrix. In linear isotropic elasticity, the bulk modulus *K* and the shear modulus *G* are linked through the gel Poisson coefficient *ν* according to *K* = 2*G*(1 + *ν*)*/*[3(1 − 2*ν*)] [55]. Applying this relation to the permanent and transient elastic branches gives *K*_perm_ = *c*(*ν*) × *G*_perm_ and *K*_trans_ = *c*(*ν*) × *G*_trans_, with *c*(*ν*) = 2(1 + *ν*)*/*[3(1 − 2*ν*)], the correction factor linking shear and bulk moduli. Equivalently, because the ZenerMedium Hamiltonian (see Equation 6) contains the product of the elastic modulus and the reference volume, the conversion from shear to volumetric mechanics can be absorbed into the scaling parameter by writing *V*_ref_ = *V*_ref_^∗^/*c*(*ν*), where *V*_ref_^∗^ is the reference volume associated with bulk moduli, while keeping *λ*_perm_ ≡ *G*_perm_ and *λ*_trans_ ≡ *G*_trans_. This interpretation is particularly useful here because *ν* is not independently measured for each gel formulation. We therefore treat *V*_ref_ as an effective mechanical scaling volume that includes both the gel reference volume and the shear-to-bulk conversion associated with the gel compressibility. In addition, as discussed in Section 3.3.3 for the relation between *V* and *V*_gyr_, systematic differences between the actual colony volume and its representation based on the gyration volume further renormalise the fitted value of *V*_ref_ .

